# GRACER: fast, reproducible HMM-based numbering of antibody and T-cell receptor sequences

**DOI:** 10.64898/2026.11.30.770188

**Authors:** Aretas Gaspariūnas, Marek Zajdel, Santiago Revale, Jessica Ginn, Sofia Krasik, Irina M. Armean, David Brocks, Amparo Toboso-Navasa, Harry Dobson, Jacob D. Galson

## Abstract

**Motivation:** Numbering antibody and T-cell receptor variable domains is the first step of repertoire analysis and of building training data for antibody and TCR language models. Public archives now hold billions of these sequences. Among existing tools, some return no germline calls, none lets its user choose or pin the germline reference, and several return sequences with an out-of-frame J segment as complete domains.

**Results:** GRACER numbers antibody, TCR, VHH and VNAR domains and, in the same pass, calls V(D)J genes, annotates CDRs and frameworks, and writes output with AIRR Community standard field names. Its germline database is built from pinned IMGT/GENE-DB or OGRDB releases and reproduced byte for byte from a lock file. GRACER numbers up to ∼43,500 sequences per second on a 10-core laptop (52× ANARCI) using about 1 GB of memory. It accepts 0.3% of sequences with a deep J-segment frameshift as complete, against 87–91% for ANARCII and immunum. On synthetic domains from 20 species missing from its database, it numbers 97.9% without error, against 95.1% for ANARCII.

**Availability and implementation:** GRACER is a pip-installable Python package (MIT licence); source code is at https://github.com/alchemab/gracer.

## 1. Introduction

Numbering schemes such as IMGT (Lefranc *et al*. 2003) and Chothia (Al-Lazikani, Lesk, and Chothia 1997) assign structurally equivalent labels to residues across sequences and species, underpinning germline assignment, antibody engineering and repertoire analysis. Numbering is also the first step in curating training data for antibody and TCR language models (Barton *et al*. 2024, Nagano *et al*. 2025), where annotation errors are carried into the training data. Repertoire sequencing routinely yields millions of reads per sample, and public archives such as the Observed Antibody Space (OAS) hold billions of antibody sequences (Olsen, Boyles, and Deane 2022) and growing numbers of T-cell receptors (Raybould *et al*. 2024). Numbering tools must also handle single-domain antibodies. Camelid VHHs (nanobodies), heavy-chain variable domains that bind antigen without a light chain, carry characteristic substitutions in framework region 2 (FR2) (Muyldermans *et al*. 1994) and are now established therapeutics (Alexander and Leong 2024); shark VNARs (variable new antigen receptors) lack complementarity-determining region 2 (CDR2) entirely (Greenberg *et al*. 1995) and are in preclinical development (Olivares-Olivares *et al*. 2026).

ANARCI (Dunbar and Deane 2016) remains the reference open-source tool, but at ∼800 sequences per second it cannot keep pace with archive-scale data. AntPack (Parkinson and Wang 2024) and immunum (ENPICOM 2026) are 12–67*×* faster, aligning against consensus scoring profiles, and ANARCII replaces alignment with a sequence-to-sequence language model (Greenshields-Watson *et al*. 2026). Speed has improved, but three gaps remain in their output.

First, no tool produces a complete annotation in one pass. Neither ANARCII nor immunum returns germline calls, and among the numbering tools evaluated here none writes an annotation table based on the Adaptive Immune Receptor Repertoire (AIRR) rearrangement schema (Vander Heiden *et al*. 2018). Germline calls must then come from a second tool, possibly against a different germline set from the one used for numbering. Second, no tool lets its user choose the germline reference separately from the software. ANARCI builds its hidden Markov models (HMMs) from whichever IMGT release is current when it is installed, so the same ANARCI version can number against different references at two sites, and nothing records which. ANARCII attributes this to the changing reference and replaces alignment with a fixed language model, arguing also that alignment fails on species missing from its reference (Greenshields-Watson *et al*. 2026). We agree on the cause but not the fix: pinning the reference makes alignment just as reproducible as a fixed model. We test the species claim in Section 3. AntPack, immunum and ANARCII ship their references inside each package release: the package version fixes the reference, but users cannot update, restrict or pin it separately. Third, ANARCII and immunum number through deep J-segment frameshifts, a sequencing artefact in bulk data, and return the wrongly translated residues as FR4; AntPack does so for about a third of them.

GRACER (Germline-Resolved Adaptive receptor Characterisation Engine for Repertoires) keeps HMM alignment and closes all three gaps (Table 1): in one pass against a pinned germline release, it numbers every domain, calls germline genes, annotates regions and writes AIRR-style output, and like ANARCI it stops at a deep J-segment frameshift. It adds an interpretable VHH score and VNAR numbering with germline calls.

**Table 1.** Features across numbering tools. *\** = supported with caveats (Supplementary Sections S1 and S9–S13).

| Feature | GRACER | ANARCI | ANARCII | AntPack | immunum |
|---|---|---|---|---|---|
| Numbering schemes (of 5) | 5/5 | 5/5 | 5/5 | 4/5 | 5/5 |
| V/J germline calls | ✓ | ✓ | – | ✓ | – |
| D and C germline calls | ✓ | – | – | – | – |
| CDR/FR annotation | ✓ | – | – | ✓ | ✓ |
| AIRR-based annotation table | ✓ | – | – | – | – |
| User-pinned germline database | ✓ | – | – | – | – |
| Memory independent of input size | ✓ | – | – | * | * |
| CPU only | ✓ | ✓ | * | ✓ | ✓ |
| Robust to deep J-segment frameshifts | ✓ | ✓ | – | * | – |
| Long CDR3 (26–40 aa) | ✓ | * | ✓ | * | ✓ |
| Multi-domain (scFv, tandem) | ✓ | ✓ | ✓ | * | ✓ |
| Camelid VHH | ✓ | ✓ | ✓ | * | ✓ |
| Shark VNAR | ✓ | – | ✓ | – | – |
| TRAV/DV dual-use loci | ✓ | – | ✓ | ✓ | ✓ |

## 2. Implementation

### Alignment

GRACER loads germline HMMs through pyhmmer (Larralde and Zeller 2023), an in-process binding to HMMER3 (Eddy 2011), so no external binaries are needed. The default backend runs HMMER3 directly, as ANARCI does. An optional backend derives position-specific scores and gap costs from the same HMMs and runs a numba-compiled (Lam, Pitrou, and Seibert 2015) profile Needleman–Wunsch (NW) alignment (Needleman and Wunsch 1970) as a fast path (Fig. 1; Supplementary Section S1). Both return every domain of a multi-domain construct such as an scFv and pass them to a single numbering step that implements IMGT, Chothia, Kabat, Martin and AHo. GRACER began from ANARCI’s code but now implements the schemes independently, keeping ANARCI’s conventions where the scheme publications leave a choice open (Supplementary Section S2). Because the HMMs are built from unrearranged V and J germlines, which lack the junction that recombination adds to CDR3, they expect only about two residues inserted between V and J, too few for a long CDR3. GRACER raises that expectation on antibody chains so that long CDR3s still align to their J gene (Supplementary Section S3).

**Figure 1.**
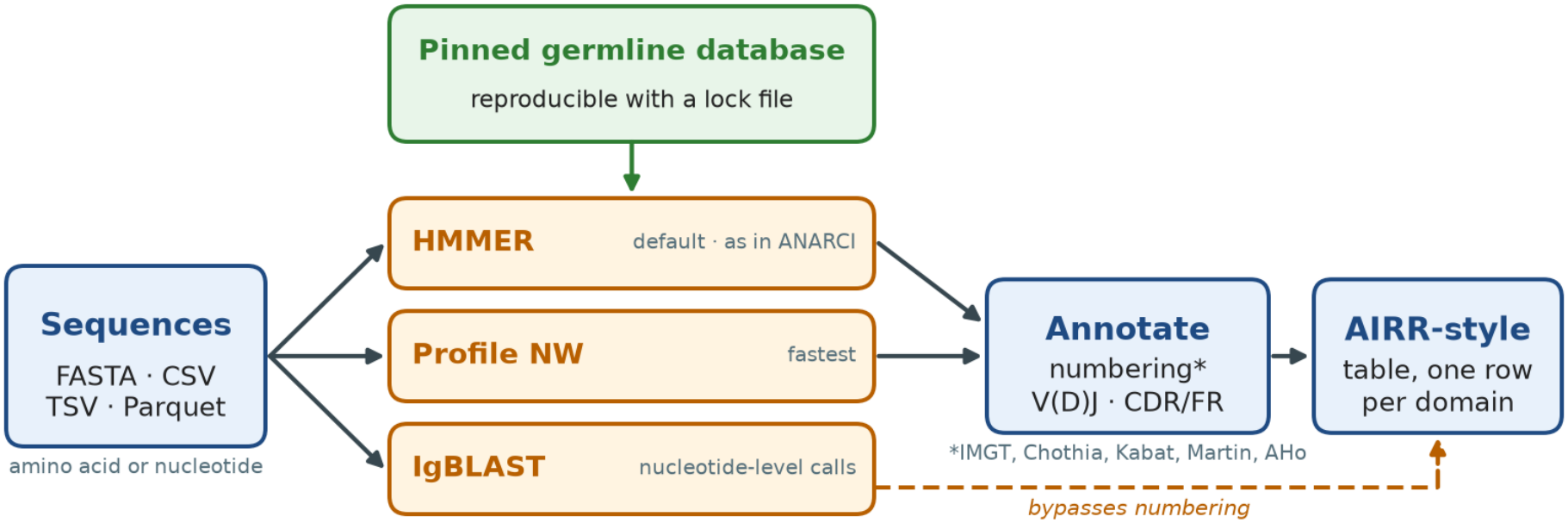
GRACER pipeline. All three alignment backends use the same pinned germline database. HMMER is the default, as in ANARCI, and uses the least memory; profile NW is the fastest; IgBLAST makes nucleotide-level calls and bypasses numbering. All three accept nucleotide input. Every backend writes one AIRR-style row per domain (example in Supplementary Section S1).

### Versioned germline database

The germline database combines germlines from IMGT/GENE-DB release snapshots (Giudicelli, Chaume, and Lefranc 2005, Heather 2026) (the default), AIRR Community OGRDB sets (Lees *et al*. 2026) and, for taxa GENE-DB lacks such as sharks, IMGT/V-QUEST (Brochet, Lefranc, and Giudicelli 2008). For human, GENE-DB and OGRDB give the same V call for *≥*98% of paired single-cell sequences on every chain (Supplementary Section S4). Each source is pinned to a release, and the build exports a lock file with every set’s version and SHA-256 hashes of the germline data and the HMM database; rebuilding from it reproduces the database byte for byte, and a mismatch is an error unless explicitly overridden. Each annotation file comes with a run record of the GRACER version, the run settings and the database’s lock file. For numbering IG domains of mixed or unknown origin, a vertebrate preset builds a database from the most completely annotated and widely used species of each vertebrate group (Supplementary Section S17).

### Annotation and output

V and J genes are called by identity against IMGT-gapped germlines, with percent identity, mismatch counts and, optionally, the positions at which the sequence differs from them; alleles tied for the highest identity are all reported. Unlike the other numbering tools, GRACER also calls D genes, from the junction the V and J germlines leave unexplained, with D–D fusions flagged as candidates (Supplementary Section S5), and C genes when the sequence extends into the constant region. Output is written as TSV, CSV or Parquet, with AIRR rearrangement-schema field names and conventions (Vander Heiden *et al*. 2018) for the amino-acid annotations it reports, and GRACER’s own columns for numbering and quality control. By default it leaves out the schema’s required nucleotide columns; there is an option to write them, empty for amino-acid input, so TSV files pass the AIRR Community validator.

### Nucleotide and truncated input

Nucleotide sequences are translated in six frames and numbered in the highest-scoring one; for nucleotide-level calls, including frameshift detection, NCBI IgBLAST (Ye *et al*. 2013) can be selected as a backend, with its databases built from the same pinned germlines (Supplementary Section S6). For sequences derived from FR1-primed amplicons, GRACER can fill in the missing FR1 residues from the called V germline in a separate column. On naive B-cell chains truncated by up to 24 residues, it restores 99.2–100% of the missing residues, within 0.5 percentage points of the AbLang2 language model (Olsen, Moal, and Deane 2024), though it cannot restore residues changed by somatic mutation, of which AbLang2 restored only 0.7–5.3% (Supplementary Section S16).

### Python API and structures

The Python API offers everything the command line does, and can also substitute residues by scheme position. Both can renumber PDB and mmCIF structures.

### VHH and VNAR

Each heavy-chain domain receives a VHH score from 0 (VH-like) to 1 (VHH-like) from the four FR2 hallmark positions (IMGT 42, 49, 50 and 52): each residue is scored against canonical VHH and VH residues with BLOSUM62, normalised per position and averaged. The score is a fixed function of four residues in the numbered output, so any call can be traced to its tetrad. VNAR germlines (nurse shark and wobbegong) come from IMGT/V-QUEST; VNAR is numbered in IMGT only, because the other schemes need a CDR2 that VNAR lacks.

## 3. Results

All benchmarks ran on an Apple M1 Pro laptop (10 cores, 16 GB, no GPU) against ANARCI, ANARCII, AntPack and immunum (Table 2); speed and memory are medians of three runs (ANARCII memory: one run), and protocols and versions are in Supplementary Section S7.

**Table 2.** Benchmark summary (Supplementary Sections S9–S14). Speed: numbering only, 100,000 bulk heavy chains (ANARCII, designed for GPU inference: n = 5,000). Memory: peak physical footprint (immunum in brackets: Polars’ streaming engine). Deep J-segment frameshifts: first J indel *≥* 16 nt from the J end, accepted as apparently complete (n = 3,652; lower is better). Long CDR3: full FR4 (*≥* 8 aa) for CDR3 *≥* 26 aa (n = 24,557). Camel repertoire: 50,000 bulk heavy-chain sequences, 79.5% VHH (VHH score *≥* 0.5). TRA and TRB: n = 5,000 each. **Bold**: best in each row, ties included; †, at 250,000 and ‡, at 100,000 sequences, where the runs were stopped.

| Metric | GRACER-HMMER | GRACER-NW | ANARCI | ANARCII | AntPack | immunum |
|---|---|---|---|---|---|---|
| Speed, CPU (seq/s) | 27,200 | 43,500 | 842 | 38 | 10,500 | **56,600** |
| Memory (MB; 2M sequences unless marked) | **605** | 988 | 11,637† | 2,181‡ | 19,110 | 25,659 (6,400) |
| Deep J-segment frameshifts accepted (%) | **0.3** | **0.3** | **0.3** | 86.8 | 35.0 | 90.6 |
| Long CDR3, full FR4 (%) | 98.7 | 98.9 | 84.0 | **99.1** | 90.3 | 98.9 |
| Camel repertoire numbered (%) | 99.9 | 99.9 | **100.0** | **100.0** | 69.5 | 98.2 |
| TRA numbered (%) | **100.0** | **100.0** | 85.3 | **100.0** | **100.0** | 92.6 |
| TRB numbered (%) | **100.0** | **100.0** | **100.0** | **100.0** | **100.0** | 94.9 |

### Concordance

On 10,000 paired single-cell chains, every tool numbers *≥*99.9% of sequences and agrees with GRACER on *≥*99.9% of IGH and 100% of IGK/IGL positions in IMGT. GRACER’s V genes agree with the nucleotide-level IgBLAST calls in the OAS export on 99.96% of IGH and 99.38% of IGK/IGL chains; ANARCI’s differ from GRACER’s on 6.1% of IGH chains, all the same germline sequence under a different IMGT name (Supplementary Section S8).

### Speed

On 100,000 bulk heavy chains (Table 2), GRACER is 32*×* (HMMER) and 52*×* (NW) faster than ANARCI and 2.6*×* and 4.2*×* faster than AntPack (Supplementary Section S9). At these rates the 1.89 billion unique human heavy chains in OAS take ∼19 h on this laptop (∼12 h with NW), against ∼26 days with ANARCI. At ∼56,600 sequences per second, immunum is 1.3*×* faster than GRACER-NW but lacks germline calls and frameshift robustness (Table 1).

### Memory

GRACER reads input in batches to a worker pool sized to the input, so its memory grows with the number of cores rather than of sequences. With ten cores on a bulk repertoire (Fig. 2), GRACER’s peak stays at ∼0.6 GB with HMMER and just under 1 GB with NW from 50,000 to 2 million sequences, while immunum and AntPack reach 25.7 and 19.1 GB at 2 million through their Python APIs. Below ∼50,000 sequences, however, GRACER’s worker pool gives it higher memory use than AntPack and immunum (Supplementary Section S10).

**Figure 2.**
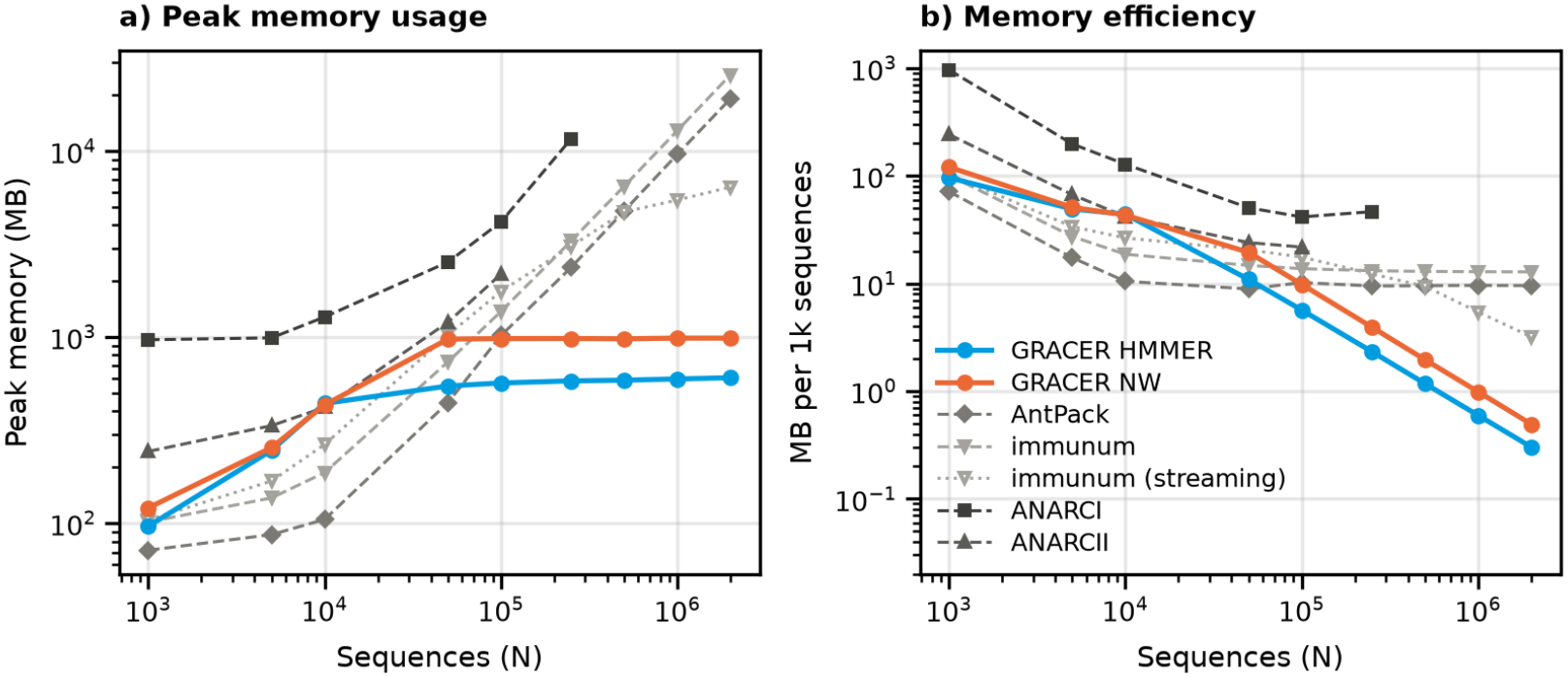
Peak physical memory footprint against input size on bulk heavy chains, log–log axes. GRACER in colour, other tools in grey; immunum through Polars’ streaming engine dotted; ANARCI run to 250,000 only, by which point it used 11.6 GB, and ANARCII (on CPU) to 100,000 (2.2 GB). (a) Absolute peak. (b) Peak per 1,000 sequences.

### Deep J-segment frameshifts

From IgBLAST’s J alignments of one Roche 454 and three Illumina MiSeq repertoires, we took 3,652 heavy-chain sequences whose first J indel lies *≥*16 nt from the J end, corrupting five or more FR4 codons. GRACER and ANARCI accept 0.3% of them as apparently complete variable domains, against 86.8% for ANARCII, 90.6% for immunum and 35.0% for AntPack, a figure lowered by sequences it rejects outright. GRACER leaves the out-of-frame residues unnumbered and reports the domain as truncated before the end of FR4. Such sequences make up an estimated 0.19% of human heavy chains in OAS (Olsen, Boyles, and Deane 2022), 35 times more often in Roche 454 than in Illumina runs, and pass length-based filters because the out-of-frame FR4 keeps a normal length (Supplementary Section S11).

### Long CDR3s

On 24,557 unique sequences with an IgBLAST CDR3 of *≥*26 aa from three HIV-donor repertoires, both GRACER backends number a full FR4 for 98.7–98.9% and match IgBLAST’s CDR3 for 99.1–99.4%, level with ANARCII and immunum. ANARCI, with HMMER’s default transition, reaches 84.0% (Supplementary Section S12).

### VHH and VNAR

Against 1,961 PLAbDab-nano VHHs (Gordon *et al*. 2025) and 6,942 conventional heavy chains (human, mouse and therapeutic), the VHH score reaches a ROC AUC of 0.988; at a 0.5 threshold it identifies 96.7% of VHHs and misclassifies 0.01% of conventional chains. Requiring the canonical hallmark residues finds only 51.1% of the VHHs at the same specificity (Supplementary Section S13). On 50,000 bulk camel sequences (Table 2), AntPack’s conserved-position check, tripped by VHH hallmark residues and 5^*′*^-truncated sequences, rejects 30.5% (Supplementary Table S13). GRACER numbers all 456 PLAbDab-nano VNARs with CDR2 left empty and calls their V and J genes; ANARCI, AntPack and immunum do not number VNARs (Supplementary Section S15).

### TCR

On 5,000 TRA and 5,000 TRB chains from paired human TCR data (Raybould *et al*. 2024), both GRACER backends number every chain (Table 2), including those using the TRAV/DV dual-use genes. ANARCI drops 14.7% of TRA chains, all of them TRAV/DV or TRAV38-1 chains that its TRAV HMM does not recognise. GRACER’s V and J calls match the IgBLAST calls made from the nucleotide sequences on *≥*99.7% and *≥*98.8% of chains, respectively. On TCR*γ* chains, FR4 is anchored on the J motif and ends where the J gene does (IMGT 127, or 129 for TRGJP1 and TRGJP2). ANARCI, ANARCII and AntPack number the first constant-region residue as 128, and no other tool numbers 129 (Supplementary Section S14).

### Generalisation to unseen species

On 1,138 synthetic domains from 20 IMGT/GENE-DB species outside the vertebrate preset (germline V and J joined by random junctions; junction positions of CDR3 not scored), GRACER numbered 97.9% without error (99.6% when its database includes each species), against 95.1% for ANARCII. All of the gap is in fish heavy chains, where ANARCII often leaves the start of FR1 unnumbered. With 15% of V residues mutated at random, GRACER numbered 97.3% and ANARCII 91.8% (Supplementary Section S17).

## 4. Conclusion

HMM-based numbering does not have to trade robustness for speed, and alignment becomes reproducible once the germline reference is pinned. Nor does it need the species’ own germlines or a learned model: on species missing from its database, GRACER numbered more domains without error than ANARCII, which was trained to generalise. Rules taken directly from germline genes also perform on par with a language model in filling in missing FR1 residues, and identify VHHs with an AUC of 0.988. When the answer is already written in known germline genes, reading it from them is cheaper than training a model to learn it. For repertoire studies and language-model training data, GRACER offers fast, robust and reproducible numbering and annotation.

## Data availability

GRACER v1.0.0 is open source under the MIT licence at https://github.com/alchemab/gracer (archived at https://doi.org/10.5281/zenodo.24684486) and installs with pip install gracer; it requires Python 3.12–3.14 on macOS or Linux (Windows through WSL2). All datasets are public. Benchmark inputs from OAS (Jaffe *et al*. 2022, Olsen, Boyles, and Deane 2022), OTS (Raybould *et al*. 2024), PLAbDab-nano (Gordon *et al*. 2025) and Thera-SAbDab (Raybould *et al*. 2020) are archived, with sources and checksums, at Zenodo (https://doi.org/10.5281/zenodo.24684813). GENE-DB release 2026-09-14 and IMGT/V-QUEST 202631-1 are pinned in lock files in the GRACER repository, which also holds the benchmark scripts and environment files used to regenerate the results from the archived inputs. IMGT germlines are CC BY 4.0 since July 2026, and OGRDB germlines are AIRR Community resources; both permit commercial use.

## Author contributions

A.G. designed and implemented GRACER, ran the benchmarks and wrote the manuscript. M.Z. reviewed the code, reported bugs, security issues and design improvements, and contributed code. J.G. contributed code, reviewed the structure-renumbering module and commented on the manuscript. S.K. evaluated the IgBLAST backend and reviewed the documentation, CLI and Python API. H.D. and S.R. evaluated GRACER, reported issues, proposed fixes and design changes that were adopted, and commented on the manuscript. I.M.A., D.B. and A.T.-N. evaluated GRACER, reported issues and commented on the manuscript. J.D.G. co-wrote the manuscript. All authors reviewed the manuscript.

## Acknowledgements

Claude (Anthropic) was used to assist with code development, benchmark analysis and manuscript writing. Co-authors also used AI agents to review and test the code. The authors reviewed and edited all AI-assisted content and take full responsibility for the accuracy of the code, results and final text.

## Supplementary material

Supplementary material follows the references.

## Supplementary Material

### GRACER: fast, reproducible HMM-based numbering of antibody and T-cell receptor sequences

Sections S1–S6 describe the implementation, S7 the benchmarking protocol, and S8–S17 the results reported in the main text.

- S1. Alignment backends and multi-domain constructs
- S2. Numbering schemes and region boundaries
- S3. V–J insertion transition for long CDR3s
- S4. Germline database: IMGT/GENE-DB and OGRDB
- S5. Germline gene assignment and D–D fusions
- S6. Nucleotide input and the IgBLAST backend
- S7. Benchmarking protocol
- S8. Concordance on paired single-cell data
- S9. Speed
- S10. Memory
- S11. Frameshifted J segments in bulk sequences
- S12. Long CDR3s
- S13. VHH identification and numbering
- S14. TCR chains
- S15. Shark VNAR
- S16. FR1 fill for N-terminally truncated sequences
- S17. Species outside the germline database

## S1. Alignment backends and multi-domain constructs

Both backends return every domain in a sequence. The Needleman–Wunsch (NW) backend finds one domain per alignment, then realigns each remaining unaligned stretch of at least 70 residues until no stretch yields a domain above the score threshold. Stretches whose best ungapped score is below 25 are skipped. This score is at most 20.4 on human IGHG1, IGKC and IGLC2 constant regions and at least 34.3 on V domains behind a (G4S)3 linker (2,000 TCR, 2,000 VHH, 456 VNAR and 600 Thera-SAbDab (Raybould *et al*. 2020) VH and VL domains), so a full-length chain needs no second alignment.

### Chain-class pre-filter

Before alignment, both backends restrict each sequence to the HMMs of one chain class (heavy, light or TCR) using an ungapped local score, similar to HMMER’s SSV filter. On 121,975 bulk and paired antibody, VHH and TCR sequences, results with and without the pre-filter have identical domains, numbering, V and J calls, bit scores and e-values on both backends, except for one chimeric heavy chain that is matched to another species’ HMM. Sequences longer than 170 aa, and sequences with no clear best chain class, are searched against all HMMs (`benchmarks/qualitative/preclassifier_equivalence.py`).

### Multi-domain constructs (main-text Table 1)

We joined Thera-SAbDab variable domains with (G4S)3 linkers into 247 test constructs: 100 scFvs (50 VH–VL and 50 VL–VH), 139 tandem scFvs (VH–VL–VH–VL, the two scFvs joined by a single G4S) and 8 VH–VH tandems. A tool passed a construct if it returned every domain in the right order and with the right chain class. Both GRACER backends and ANARCI passed all 247. AntPack’s PairedChainAnnotator passed every scFv but no tandem, because it returns at most one heavy and one light domain. ANARCII passed 246 of 247 in its scFv mode (`number(seqs, scfv=True)`), returning one tandem scFv as heavy–heavy–light, and none with its default call. immunum passed all 247 with `number_domains` and none with `number`. AntPack’s SingleChainAnnotator returns one domain per sequence, so it passed none (`benchmarks/qualitative/multi_domain_support.py`).

### Example

A single polypeptide is given as one record, linker included; separate chains go in separate records. For pembrolizumab’s VH and VL joined by a (G4S)3 linker, `gracer annotate scfv.fasta --assign-germline --regions` writes one row per domain (selected columns):

~~~
sequence_id   domain_idx   locus   sequence_aa_start   sequence_aa_end   cdr3_aa
0             0            IGH     1                   120               ARRDYRFDMGFDY
0             1            IGK     136                 246               QHSRDLPLT
domain_idx    v_call                                j_call
0             IGHV1-2*02,IGHV1-2*06,IGHV1-2*07 IGHJ4*01,IGHJ4*02,IGHJ4*03
1             IGKV3-20*02                              IGKJ4*01,IGKJ4*02
~~~

Both rows carry the record’s `sequence_id`, its 0-based position in the input, and `domain_idx` numbers its domains from 0, N to C. `sequence_aa_start` and `sequence_aa_end` are 1-based and inclusive, so the linker is residues 121–135. Input labels such as FASTA headers are joined back on `sequence_id` (`docs/output-format.md`).

## S2. Numbering schemes and region boundaries

IG chains can be numbered in IMGT (Lefranc *et al*. 2003), Chothia (Al-Lazikani, Lesk, and Chothia 1997), Kabat (Kabat 1992), Martin (Abhinandan and Martin 2008) and AHo (Honegger and Plückthun 2001), and TCR chains in IMGT and AHo.

### Agreement with ANARCI

GRACER began from ANARCI’s code and keeps ANARCI’s conventions for the scheme rules and for insertions at CDR boundaries where the scheme publications leave a choice open. We numbered the 10,000 paired single-cell chains of Supplementary Section S8 (5,000 heavy, 5,000 light) with both GRACER backends and ANARCI in all five schemes, and compared the numbered residues of each chain by position and insertion code. Every tool numbered every chain in every scheme. In each scheme, GRACER matches ANARCI exactly on all light chains and on 4,995 of the 5,000 heavy chains (99.9%), and the two GRACER backends agree on every chain. The five heavy chains that differ are the same in every scheme. Each has a CDR3 of 24–28 aa, and ANARCI stops numbering it before FR4, the CDR3-length failure described in Supplementary Section S12 (`benchmarks/qualitative/scheme_concordance.py`). The heavy and light chains of adalimumab, evolocumab, lecanemab and pembrolizumab also match ANARCI exactly in all five schemes (`benchmarks/qualitative/scheme_fidelity.py`).

### Region boundaries

Published CDR definitions vary, most of all for Chothia. GRACER’s `chothia` follows the definitions on bioinf.org.uk (revised June 2021), with the older ones available as `chothia_legacy`, and `martin` uses the AbM definitions (Supplementary Table S1). AHo has no standard CDR definition. All benchmarks in this paper use IMGT.

**Supplementary Table S1.** FR and CDR boundaries per scheme and chain type (inclusive). Insertion positions such as 31A belong to the region of their base position.

| Scheme | Chain | FR1 | CDR1 | FR2 | CDR2 | FR3 | CDR3 | FR4 |
|---|---|---|---|---|---|---|---|---|
| IMGT | H / L | 1–26 | 27–38 | 39–55 | 56–65 | 66–104 | 105–117 | 118–128 |
| Chothia | H | 1–25 | 26–32 | 33–51 | 52–56 | 57–95 | 96–101 | 102–113 |
| Chothia | L | 1–25 | 26–32 | 33–49 | 50–52 | 53–90 | 91–96 | 97–108 |
| Chothia-legacy | H | 1–25 | 26–32 | 33–51 | 52–56 | 57–94 | 95–102 | 103–113 |
| Chothia-legacy | L | 1–23 | 24–34 | 35–49 | 50–56 | 57–88 | 89–97 | 98–108 |
| Kabat | H | 1–30 | 31–35 | 36–49 | 50–65 | 66–94 | 95–102 | 103–113 |
| Kabat | L | 1–23 | 24–34 | 35–49 | 50–56 | 57–88 | 89–97 | 98–107 |
| Martin | H | 1–25 | 26–35 | 36–49 | 50–58 | 59–94 | 95–102 | 103–113 |
| Martin | L | 1–23 | 24–34 | 35–49 | 50–56 | 57–88 | 89–97 | 98–108 |
| AHo | H / L | 1–25 | 26–42 | 43–57 | 58–77 | 78–106 | 107–138 | 139–149 |

## S3. V–J insertion transition for long CDR3s

### Mechanism

Each germline HMM joins a 108-column V region and a 20-column J region into one 128-state profile, and CDR3 is emitted as insertions from state I108. The training alignment contains no junctions, so hmmbuild sets the I→I transition there to about 0.46, an expected insertion of ∼1.9 residues. GRACER raises it to 0.93 (∼14 residues) when it loads IG HMMs. The NW backend takes its gap costs from the modified HMM.

### Choice of value

If the value is too low, alignments of long CDR3s stop before FR4. If it is too high, an alignment can skip the conserved Cys at IMGT 104. We varied I→I from 0.80 to 0.99 on eleven heavy-chain HMMs (GENE-DB human IGH, the same rebuilt from subsets or all of its V alleles, OGRDB human, GENE-DB mouse and a multi-species set), and on a GENE-DB alpaca HMM, with two test sequences: an OAS heavy chain with a 22-aa CDR3, to detect a misplaced Cys, and a synthetic sequence with a 63-aa CDR3. The long CDR3 needs at least 0.90–0.92 on every human HMM and 0.92 on alpaca. Where Cys misplacement depends on the value, it starts at 0.95 or higher; on four HMMs it occurs at every value, including hmmbuild’s. We use 0.93 because at 0.94 one CAP351 clonal family with a ∼20-residue FR3 insertion splits into two domains, both below the score threshold. Across the whole range, the IMGT numbering of at most 0.37% of human heavy domains changes (0.51% for alpaca), and of no light-chain domain (`benchmarks/qualitative/junction_ii_sensitivity.py`).

### TCR chains

TCR CDR3s vary less in length (median ∼12 aa for TRA and ∼13 aa for TRB), so TCR HMMs keep hmmbuild’s value.

### Effect on paired data

On 10,000 heavy chains from OAS paired single-cell data (1287156, Jaffe *et al*. 2022), 26 alignments (0.26%) with hmmbuild’s value stopped before IMGT 123 although the sequence had a conserved Cys104 and at least four further residues. With the modified value, none did. We used paired data because they lack the J frameshifts of bulk sequences (Supplementary Section S11). Results on bulk repertoires are in Supplementary Section S12.

## S4. Germline database: IMGT/GENE-DB and OGRDB

### Build

A build configuration lists the germline sources (IMGT/GENE-DB (Giudicelli, Chaume, and Lefranc 2005) through the genedb-releases archive (Heather 2026), OGRDB (Lees *et al*. 2026), or the IMGT/V-QUEST (Brochet, Lefranc, and Giudicelli 2008) reference directory), the species, and a version for each set. IMGT/GENE-DB numbers its releases but does not consistently host past ones; the genedb-releases archive keeps dated snapshots of them that can be pinned. The default build uses IMGT/GENE-DB, whose allele names ANARCI and IgBLAST also use.

### IMGT/GENE-DB vs OGRDB

We built one human database from OGRDB only (`IGH_VDJ` v10, `IGKappa_VJ` v5, `IGLambda_VJ` v4, `IGHC` v1) and one from IMGT/GENE-DB only (release `2026-09-14`), and ran GRACER-NW with each on the OAS paired single-cell dataset 1287171 (Jaffe *et al*. 2022) (n = 43,678). The V gene agrees for ≥98% of sequences on every chain (Supplementary Table S2). For every sequence we also recorded which build gave the higher V identity, whether or not the V genes agreed; a shared V gene can still come with different best alleles and identities.

**Supplementary Table S2.** V-gene agreement between OGRDB and IMGT/GENE-DB builds, and which build gave the higher V identity over all sequences. Gene agreement and identity ties are separate measures.

| Chain | n | V-gene agreement | OGRDB higher | GENE-DB higher | Tied | OGRDB V alleles | GENE-DB V alleles |
|---|---|---|---|---|---|---|---|
| Heavy | 21,839 | 98.20% | 1 | 192 | 21,646 | 199 | 298 |
| Kappa | 13,439 | 99.05% | 0 | 8 | 13,431 | 77 | 89 |
| Lambda | 8,400 | 100.00% | 1 | 0 | 8,399 | 84 | 95 |

Where GENE-DB gave the higher identity, the better-matching allele is missing from OGRDB for all 192 heavy chains and all eight kappa chains (seven IGKV3-20*02, one IGKV3D-15*04). On lambda chains the two builds share a V allele for all but one sequence, which OGRDB assigns to its novel allele IGLV2-14*01_g168t_t198g_c337t with a higher identity.

## S5. Germline gene assignment and D–D fusions

V and J identity is counted over the germline positions between the sequence’s first and last numbered residues, so truncated sequences are not penalised for positions they do not cover. D genes are called for IGH, TRB and TRD. C genes are called on the residues after the domain, if at least 20 remain, by identity from their first residue against each C reference (for GENE-DB builds, the first exon); a best identity below 60% gives no call.

### D calls

CDR3 residues that match the end of the V germline or the start of the J germline are removed first, so D is searched for only in the junction that remains. Each D allele is aligned without gaps in its three forward frames, scoring +1 per match and −1 per mismatch over its best stretch. The best stretch scoring ≥4 (four identical residues, or 12 nt) gives the D call; on TRB and TRD, whose D genes translate to only 3–5 residues, the minimum is 3. A D–D fusion (`d2_call`) is reported when two non-overlapping stretches each score ≥5 and together score more than the best single stretch. We set this second threshold to 5 by comparing real junctions with shuffled ones: with 4, real repertoires received D–D calls about as often as shuffled junctions; with 5, about 50 times as often (see D–D rates below). Inverted D genes are not called. On 984,481 sequences from six repertoires, inverted matches were no more frequent in real junctions than in shuffled ones. They became more frequent only at a stricter threshold, which left 50 calls (`benchmarks/qualitative/d_call_agreement.py`).

### D–D rates

In two IGH studies, one single-cell (Jaffe *et al*. 2022) and one bulk (Rubelt *et al*. 2016), 0.04– 0.19% of sequences with a D call received a D–D call, almost all with CDR3s of 19 aa or longer. With their junction residues shuffled, the same 115,493 sequences received 3 D–D calls (0.003%) instead of 151 (0.13%). IgScout finds a higher rate, 0.35–0.60%, from nucleotide sequences in other data sets (Prabakaran *et al*. 2025). The difference is consistent with amino acids being unable to resolve a second D shorter than about five residues. These are therefore candidate rates, not an estimate of how common D–D fusions are.

### Nucleotide confirmation

For each D–D candidate we took the nucleotide CDR3 from the OAS export and searched it for two IGHD stretches of ≥12 nt with at most one mismatch, overlapping by at most 2 nt, following Prabakaran *et al*. (2025). Of the 151 candidate sequences, which carry 96 unique CDR3s (bulk sequences repeat CDR3s), 91 unique CDR3s (94.8%) were confirmed (Supplementary Table S3). As a control, we shuffled the nucleotide CDR3 of each of the 151 candidate sequences ten times (1,510 shuffled CDR3s) and repeated the search. Shuffling synonymous codons leaves the amino-acid sequence, and so GRACER’s D–D call, unchanged, but replaces germline bases, mostly at the third codon position, so a stretch copied from a D gene no longer matches it base for base; 7.6% of the shuffled CDR3s passed the nucleotide search. Shuffling nucleotides freely gave 0.13%. Real CDR3s were confirmed far more often, so the confirmation reflects nucleotide-level evidence, not the amino-acid match alone. GRACER reports D–D fusions as candidates, which should be checked at the nucleotide level before quantitative use.

**Supplementary Table S3.** Nucleotide-level confirmation of amino-acid D–D candidates, counted per sequence (151 in total; bulk sequences repeat CDR3s, so these are the 96 unique CDR3s of the text, and every copy of a CDR3 had the same outcome). SC, single-cell.

| Cell type | Candidates | Confirmed | Rate | 95% CI |
|---|---|---|---|---|
| Naive (SC) | 46 | 43 | 93.5% | 82.5–97.8% |
| Activated (SC) | 5 | 5 | 100% | 56.6–100% |
| Naive (bulk) | 84 | 82 | 97.6% | 91.7–99.3% |
| Activated (bulk) | 16 | 16 | 100% | 80.6–100% |

## S6. Nucleotide input and the IgBLAST backend

### Translated reads

With `--nucleotide`, the HMMER and NW backends translate each read in its six frames; a codon with an ambiguous base becomes X. Each translation is cut 20 residues past its last match to `[WF][GA].G..[LVIF]` (IMGT 118–121 and FR4’s first hydrophobic residue, at 124), which drops most of a constant region that would otherwise lengthen the alignment; the cut is skipped when C genes are called. The frame whose cut translation scores highest by the ungapped score of the chain-class pre-filter (Supplementary Section S1) is aligned and numbered as an amino-acid sequence. The frame rule and the cut were set on three OAS units (Olsen, Boyles, and Deane 2022) (Jaffe 1279049, Rubelt SRR2905655, Bashford-Rogers ERR220445) and checked on reads not used to set them (`benchmarks/qualitative/nucleotide_input_eval.py`).

### Frame choice

The reference is the frame whose translation contains IgBLAST’s `sequence_alignment_aa` from the OAS or OTS export. The highest-scoring frame was IgBLAST’s on all 6,000 held-out human IG reads (Jaffe 1279053 heavy and light (Jaffe *et al*. 2022), Rubelt SRR2905697 IgG (Rubelt *et al*. 2016), ERR3004231 light chains (Vázquez Bernat *et al*. 2019)), all 35,622 OTS TCR α and β reads (Raybould *et al*. 2024), and all 25,651 mouse heavy-chain reads with a reference (ERR1759628–36 (Greiff *et al*. 2017)). No single score separates right from wrong frames (IgBLAST’s frame scored as low as 33.1, the best wrong frame as high as 38.5), but on every read the right frame scored higher. GRACER-HMMER numbered 5,995, 35,622 and 25,645 of these reads, every one in IgBLAST’s frame. Its `junction_aa` equalled the export’s on 99.9%, 100% and 96.1% of them; numbering IgBLAST’s own translation of the same reads gave 99.9%, 100% and 95.5%, as that translation often ends a few residues into J.

### J cut

In a 14-species vertebrate database with human and mouse TCR (`benchmarks/lockfiles/nucleotide_motif.lock.yml`), the motif matches 160 of 218 IG J alleles (57 of the 58 misses are from cartilaginous fish), 162 of 163 TR J alleles and no V allele; a read whose J lacks it is simply not cut. We chose it over the shorter `[WF]G.G[TS]`, which also matches the CDR2 of 13 mouse IGHV2 and trout V alleles and so could cut a read inside its V domain. Compared with translating whole reads, the cut changed 3 of 6,000 human IG reads (two of them numbered only when cut), no TCR read and 9 of 25,652 mouse reads, each with an FR4 mutated past the motif and now flagged `fwr4_short`. It cut 96.8%, 99.0% and 57.6% of the reads.

### Frameshifts

A translated read is numbered in one frame. We deleted one nucleotide at IMGT 45, 110 or 122 in 2,000 full-length heavy chains (Jaffe 1279053) that numbered cleanly. At 45 the junction was kept, and 86.8% of reads carried a stop codon. At 122 the junction was kept and every read was flagged `fwr4_short`. At 110, which 1,805 of the reads occupy (shorter CDR3s leave it empty), 81.2% lost the junction (`cdr3_partial`), and 17.7% got a different one with `productive` true: past the deletion, the out-of-frame J offers a Trp taken for IMGT 118. All but one of those have J identity below 0.7, which no intact read has, and 89% are flagged `fwr4_short`; filtering on either signal removes all of them in this set. IgBLAST aligns nucleotides and reports such reads as non-productive, so it remains the backend for data where frameshifts are common.

### Output

With `--nucleotide`, each row also carries the read oriented to its frame (`sequence`, `rev_comp`), its translation (`sequence_aa`), the domain’s span in it (`v_sequence_start`, `j_sequence_end`) and, with regions, the nucleotide `junction`: the codons of `junction_aa`. There is no nucleotide alignment, and identities stay amino-acid. The IgBLAST nucleotide backend passes IgBLAST’s `sequence_alignment`, `germline_alignment`, CIGAR strings and `junction` through. With `--airr-strict`, every column the AIRR rearrangement schema requires is written, empty where GRACER has no value, and TSV files pass `airr.validate_rearrangement` (airr-standards 2.0); on amino-acid input the nucleotide columns stay empty.

### Speed

On 20,000 full-length 10x reads (Jaffe 1279053) with a human IG database and ten cores, translated input ran at 8,705 reads per second with HMMER and 11,540 with NW, and the IgBLAST backend at 403 (medians of three).

### IgBLAST backend

The IgBLAST backend (Ye *et al*. 2013) converts IgBLAST’s V(D)J calls into GRACER output without numbering, using BLAST databases built from the same pinned germlines as the HMMs. `igblastp` does not assign J genes (no release from 1.3.0 to 1.22.0 has `-germline_db_J`), so GRACER aligns the query to the J database with BLASTP. BLASTP aligns locally: it ends the J alignment where the sequence stops matching the germline, so mismatched junction residues do not count against identity. The HMM-based backends count every J germline position the sequence covers (Supplementary Section S5). J identities from `igblastp` are therefore about 3 percentage points higher and should not be compared or pooled with those from the other backends.

## S7. Benchmarking protocol

### Hardware and timing

All benchmarks ran on a 2021 MacBook Pro (Apple M1 Pro, 10 CPU cores, 16 GB RAM, no GPU), and every tool could use all cores. Times are medians of three runs, each in a new Python process; every run was within 4.3% of its median except the first immunum `segment()` run, 21% slower. Speed was measured with GRACER’s `number()` and memory with `stream()`. GRACER and ANARCI were restricted to human germlines; AntPack and immunum have no species option for numbering.

### Tool versions

GRACER `v1.0.0`; ANARCI 2024.05.21 from bioconda (Dunbar and Deane 2024); ANARCII 2.0.6 from PyPI (Greenshields-Watson *et al*. 2026) (accuracy model, `Anarcii(seq_type=“antibody”)`); AntPack 0.3.8.6.2 from PyPI (Parkinson and Wang 2024); immunum 2.1.0 from PyPI (ENPICOM 2026) (Polars plugin, Polars 2.1.0; references built from IMGT/GENE-DB 202641-7); NCBI IgBLAST 1.22.0 (bioconda build `h06349c1_2`). Versions are pinned in `benchmarks/requirements.txt` and `benchmarks/environment.yml`. The later patch releases on the same lines change nothing these benchmarks use, judging from the source of the PyPI releases: between ANARCII 2.0.6 and 2.0.8 the model weights and numbering code are identical, and the only code change builds a copy of a failed sequence’s record instead of modifying it; between AntPack 0.3.8.6.2 and 0.3.8.6.3 the only source changes are in DNA translation, which protein input does not use. AntPack 0.3.9 and later are licensed for noncommercial academic use only and require a licence key, so we used the last GPL-licensed release line. The calls used for each tool are in `benchmarks/performance/tools/`.

### Datasets

Speed was measured on 100,000 OAS (Olsen, Boyles, and Deane 2022) heavy chains from ERR220445 (Bashford-Rogers *et al*. 2013). Other datasets are named in each section. All benchmark input files are archived at Zenodo (https://doi.org/10.5281/zenodo.24684813) with their source URLs and checksums.

### Memory

A separate process recorded the physical footprint (macOS `phys_footprint`) of the measured process and all its child processes every 50 ms, so worker processes are included. We used physical footprint because resident set size leaves out compressed and swapped-out memory, and an external sampler because a sampler thread inside the measured process stalls while a tool holds Python’s global interpreter lock. Values are absolute peaks: they include the Python interpreter, the tool’s imports and its loaded models, as a user’s process would. Each tool first numbered 100 sequences to load its models; GRACER did so in a separate process, because a run’s main process never loads them. 1 MB is 2^20^ bytes. GRACER, AntPack, immunum and ANARCI values are medians of three runs; ANARCII was run once. Repeats agreed within 20 MB for GRACER, 87 MB for AntPack, 43 MB for immunum and 35 MB for ANARCI up to 50K (0.39 GB at 100K, 1.2 GB at 250K); with Polars streaming, immunum’s peak varied by up to 0.31 GB below 1M and by 1.6–1.7 GB at 1M and 2M.

### Germline releases

All GRACER runs use IMGT/GENE-DB release `2026-09-14` and IMGT/V-QUEST `202631-1`, except the OGRDB comparison in Supplementary Section S4. The other tools use the references bundled with the versions above. Exact versions are in the lock files listed under Data availability.

## Concordance

Numbering concordance is measured against GRACER-HMMER (GRACER-NW for the camel sequences of Supplementary Section S13). For every tool, it is the share of positions numbered by both tools that carry the same residue, averaged over chains; on TCR chains, positions numbered by either tool are compared (Supplementary Section S14). V-gene concordance is agreement at gene level, ignoring the allele. Coverage is the share of input sequences that a tool numbers.

### Reproduction

The commands that produce Supplementary Tables S5 and S6 and main-text Figure 2 are listed in `benchmarks/performance/README.md`. Scripts for the other analyses are named in each section.

## S8. Concordance on paired single-cell data

On the OAS paired single-cell dataset 1287171 (Jaffe *et al*. 2022), every tool numbers ≥99.9% of chains and agrees with GRACER-HMMER at ≥99.9% of positions; ANARCI and AntPack call a different V gene for 6.1% of IGH chains (Supplementary Table S4). Against the nucleotide-level IgBLAST V calls in the OAS export, GRACER agrees on 99.96% of IGH and 99.38% of IGK/IGL chains, and ANARCI on 93.74% and 99.18%; IgBLAST also reports tied genes, so here any shared gene counts as agreement.

**Supplementary Table S4.** Coverage and concordance on paired IGH (n = 5,000) and IGK/IGL (n = 5,000; 3,072 kappa, 1,928 lambda) chains. Numbering concordance is the share of positions numbered by both the tool and GRACER-HMMER that carry the same residue, averaged over chains; positions only one tool numbers, such as residues a sequence does not cover, are not compared. V-gene concordance compares the gene of each tool’s first listed allele, over chains both tools assign a V gene to.

| Tool | Chain | Coverage | Numbering concordance | V-gene concordance |
|---|---|---|---|---|
| GRACER-HMMER | IGH | 100% | 100% | 100% |
| GRACER-NW | IGH | 100% | 100% | 100% |
| ANARCI | IGH | 100% | 99.9% | 93.9% |
| ANARCII | IGH | 100% | 100% | N/A |
| AntPack | IGH | 99.9% | 100% | 93.9% |
| immunum | IGH | 100% | 100% | N/A |
| GRACER-HMMER | IGK/L | 100% | 100% | 100% |
| GRACER-NW | IGK/L | 100% | 100% | 100% |
| ANARCI | IGK/L | 100% | 100% | 99.3% |
| ANARCII | IGK/L | 100% | 100% | N/A |
| AntPack | IGK/L | 99.9% | 100% | 99.4% |
| immunum | IGK/L | 100% | 100% | N/A |

### IGH V-gene differences

Every IGH chain where GRACER and ANARCI call different V genes matches the same germline sequence under two IMGT names. GRACER reports all alleles tied for the highest identity; ANARCI and AntPack report one. `IGHV3-33*01` and ANARCI’s `IGHV3-30-5*03` are identical (∼4.5% of IGH chains); GENE-DB release `2026-09-14` no longer has the second name, which ANARCI’s 2024 database keeps. In ∼1.6% of chains the sequence matches four identical alleles in ANARCI’s database; GRACER reports the three `IGHV4-31*` names its database contains, and ANARCI reports `IGHV4-30-4*09`. Compared by sequence, ANARCI’s allele is among GRACER’s for 99.90% of IGH chains (`benchmarks/qualitative/v_call_label_ties.py`).

## S9. Speed

Supplementary Table S5 gives the times behind the main-text rates. With germline and region output, GRACER-HMMER is ∼21× faster than the IgBLAST backend. IgBLAST was timed with a human-only IG database (IMGT/GENE-DB `2026-09-14`) because its run time grows with database size; for human heavy chains GRACER loads only the human IGH HMM, so its time does not depend on the other species in the database. immunum ran through its Polars plugin, which uses all ten cores; its Python `Annotator` and command-line tool use one.

ANARCII numbered ∼38 sequences per second (5,000 sequences, three-run median), ∼1,160× slower than GRACER-NW. Its published rate on an NVIDIA A100 GPU with the same accuracy model, ∼70,000 sequences per minute (∼1,170 per second) (Greenshields-Watson *et al*. 2026), is ∼23× below GRACER-HMMER’s rate on this laptop.

**Supplementary Table S5.**
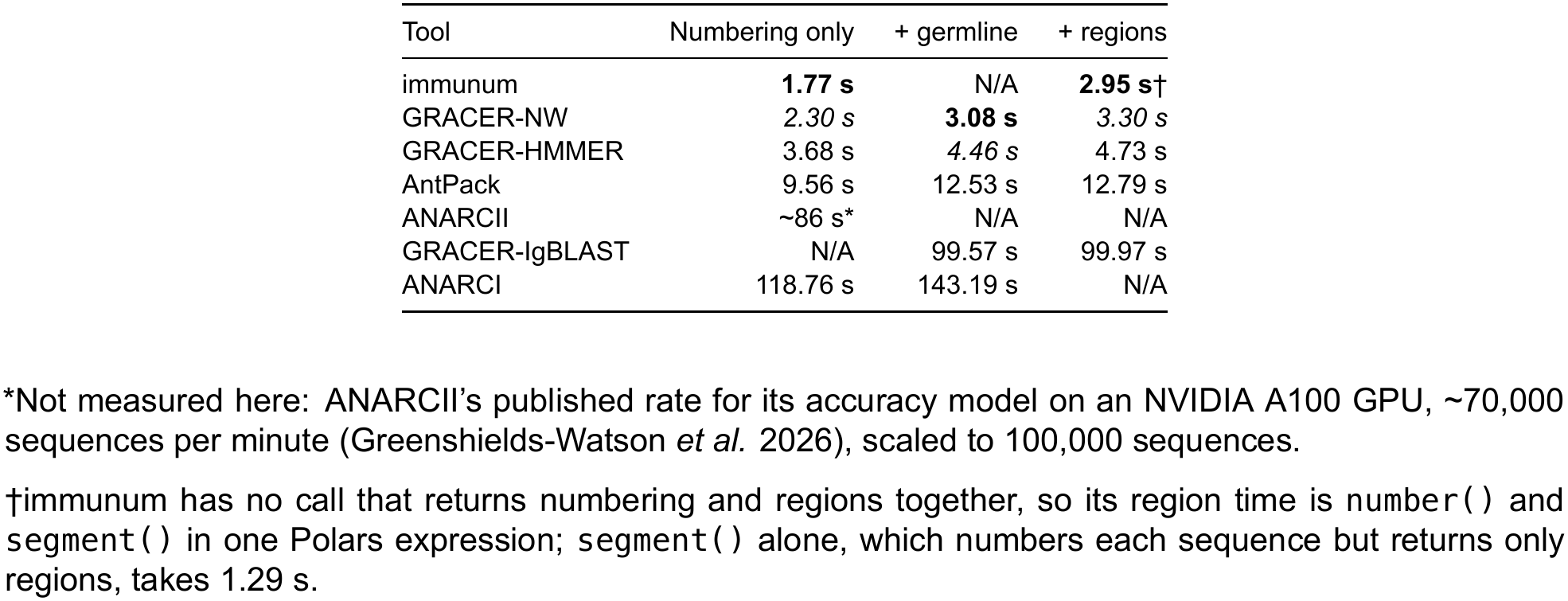
Run time on 100,000 OAS heavy chains (ERR220445), medians of three runs, fastest first by numbering time. GRACER-IgBLAST does no numbering and is placed by its germline time. Bold, fastest in each column; *italic*, second fastest.

## S10. Memory

Memory was measured from 1K to 2M sequences on the heavy chains of the three HIV-donor bulk repertoires in Supplementary Section S12 (Z258, CAP351 and CAP256, read in that order; 2.59M unique sequences) (Supplementary Table S6; main-text Figure 2). GRACER read from a file path. We ran AntPack, ANARCI and ANARCII (accuracy model, on CPU) through their Python APIs, which hold the whole input in memory. AntPack’s command-line tool also has an `--offline` mode that reads a FASTA file one record at a time. Numbering only, it peaked at 92 MB at every size from 100K to 1M, on one core at ∼4,500 sequences per second (`benchmarks/performance/tools/bench_antpack_cli_memory.py`). immunum was run on an in-memory Polars data frame, as in its own benchmark script, and separately through Polars’ streaming engine.

From 50K to 2M sequences, GRACER-HMMER’s peak varies by 59 MB (546–605 MB) and GRACER-NW’s by 13 MB (975–988 MB). With ten cores, immunum uses more memory than GRACER-HMMER from 50K, and immunum and AntPack both use more than either backend from 100K; these crossovers move to larger inputs as the core count rises (see Worker pool below). AntPack needs 9.5–10.2 MB and immunum 12.8– 13.8 MB per 1,000 sequences from 100K to 2M, and both 2M runs exceeded the laptop’s 16 GB and swapped. Up to 50K GRACER uses more memory than AntPack and immunum (0.43–0.44 GB at 10K) because of its worker pool. ANARCII’s peak grows with the input, from 243 MB at 1K to 2,181 MB at 100K, the largest size we ran at its ∼38 sequences per second on CPU. ANARCI uses the most memory at every size it was run.

**Supplementary Table S6.**
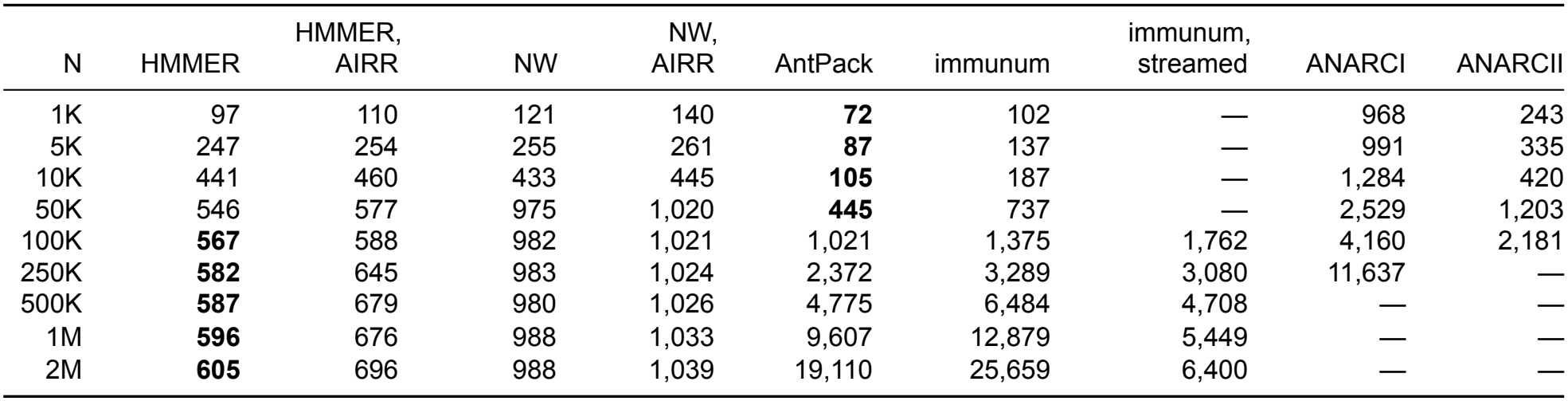
Peak physical footprint (MB) of the whole process tree on HIV-donor bulk heavy chains, every tool at `ncpu=10`. HMMER and NW are the GRACER backends numbering only (`stream()`); the AIRR columns are `annotate`, which also writes AIRR output. immunum ran on an in-memory data frame, or through Polars’ streaming engine from 100K. Medians of three runs (ANARCII: one run; ANARCI not run past 250K, where it already used 11.6 GB, and ANARCII not past 100K). **Bold**, lowest at each N.

### Worker pool

GRACER starts one worker per 1,250 sequences with HMMER or per 2,500 with NW, up to the number of cores, and uses no pool at 1K. The pool reaches full size at 12.5K (HMMER) and 25K (NW), which explains the rise between 1K and 10K in main-text Figure 2. Each worker adds 41 MB with HMMER and 89 MB with NW, measured by varying `ncpu` from 2 to 10 on 50K sequences (r^2^ ≥ 0.99). Once the pool is full, memory no longer grows with the number of sequences, but the plateau, and the input size at which it is reached (1,250 or 2,500 sequences per core), scale with the number of cores. If the per-worker cost holds above ten workers, which we did not measure, a 64-core machine would plateau at ∼2.8 GB with HMMER and ∼5.8 GB with NW, from ∼80K and ∼160K sequences. That is still well below in-memory AntPack and immunum at 2M, and just below immunum through Polars streaming (6.4 GB) for NW. `--ncpu` caps the pool, and with it the memory.

### AIRR output

`annotate` also builds and writes AIRR rows, as the command line does. Its peak is up to 92 MB above `stream()` with HMMER and up to 51 MB with NW, so with NW it slightly exceeds 1 GB (1,020–1,039 MB from 50K).

### immunum with Polars streaming

Polars’ streaming engine can apply immunum to a lazily read file in batches. We numbered a CSV with `scan_csv` and `sink_parquet` (immunum 2.1.0, Polars 2.1.0). The peak rises from 1.8 GB at 100K to 6.4 GB at 2M (spread over three runs 1.7 GB), against 25.7 GB in memory, in about half the time (34 s against 60 s at 2M, where the in-memory run swaps). This figure includes writing the output, as GRACER’s `annotate` does. From 100K both GRACER backends use less memory, and GRACER streams without the user building a Polars pipeline.

## S11. Frameshifted J segments in bulk sequences

A single-base insertion or deletion in J, usually a sequencing error, shifts the reading frame of a bulk read. The translation after that point is out-of-frame J, but it often still has a Trp near IMGT 118, so a tool that aligns through it reports an FR4 of normal length that length-based filters accept.

### Reference set

A sequence is J-frameshifted when the net indel length of IgBLAST’s J alignment (`j_cigar` in the OAS export) is not a multiple of 3, a definition independent of every tool tested. Such sequences make up 18.0% of a Roche 454 run (ERR220445 (Bashford-Rogers *et al*. 2013); 163,052 sequences) and 0.2–3.4% of three Illumina MiSeq runs from HIV donors (Huang *et al*. 2016, Johnson *et al*. 2018, Setliff *et al*. 2018) (Supplementary Table S8). OAS labels all of them productive. In the first 50,000 sequences of ERR220445, only 5 of the 6,502 frameshifted sequences also have a V frameshift. The last 11 residues of their translated FR4 match the germline FR4 at a median identity of 0.18, against 1.00 for the other 43,498 sequences. Among the 5,000 heavy chains of the paired single-cell dataset (Supplementary Section S8), the same criterion flags none. With the low FR4 identity above, this points to errors in the bulk sequencing data rather than in IgBLAST’s alignment.

### Acceptance rates

We numbered up to 2,000 frameshifted sequences per dataset (5,745 in total) with every tool (Supplementary Table S7). A tool accepts a sequence when it reports a CDR3 and an FR4 of at least 8 aa each. FR4 is encoded by the last 34 nt of J, so an indel within 9 nt of the J end leaves at least eight FR4 codons in frame, and every tool accepts 90–99% of such sequences. For deep J-segment frameshifts (first indel ≥16 nt from the J end; n = 3,652), GRACER and ANARCI accept 0.3%, ANARCII 86.8% and immunum 90.6%. AntPack accepts 35.0%, a figure lowered by the sequences it rejects outright. GRACER leaves the out-of-frame residues unnumbered and sets `complete_vdj` to F, so these sequences can be filtered out. Numbering the raw reads with `--nucleotide` instead accepts 0.47% (HMMER) and 0.41% (NW); the extra reads extend past IgBLAST’s alignment, where the out-of-frame translation ends in a germline-like FR4 (`benchmarks/qualitative/j_frameshift_replication.py --nucleotide`). On sequences with an intact J, every tool except AntPack accepts 96–99% in every dataset.

**Supplementary Table S7.** Share of J-frameshifted heavy-chain sequences accepted as apparently complete (CDR3 and FR4 ≥8 aa), by distance of the first J indel from the end of IgBLAST’s J alignment; 5,745 sequences from one Roche 454 and three Illumina MiSeq datasets.

| First indel from J end | Sequences | GRACER-HMMER | GRACER-NW | ANARCI | ANARCII | immunum | AntPack |
|---|---|---|---|---|---|---|---|
| ≤9 nt | 1,027 | 98.3% | 98.2% | 98.1% | 99.0% | 99.1% | 90.5% |
| 10–15 nt | 1,066 | 93.7% | 78.7% | 93.6% | 97.5% | 97.5% | 85.2% |
| 16–21 nt | 604 | 0.8% | 0.5% | 0.8% | 96.4% | 94.4% | 77.0% |
| 22–27 nt | 1,042 | 0.0% | 0.0% | 0.0% | 97.5% | 95.6% | 52.5% |
| ≥28 nt | 2,006 | 0.3% | 0.3% | 0.2% | 78.3% | 86.8% | 13.3% |

### Out-of-frame FR4s

The most frequent FR4s ANARCII reports on frameshifted sequences are `VGPGNPGHRLL` (605 sequences), `WAREPWSPSPQ` (354), `WGQGPWSPSPQ` (302), `WGQGNPGHRLL` (253) and `WAKGQWSPSPQ` (163), and immunum’s are almost the same (Supplementary Figure S1). Each is germline J translated in a shifted frame. For example, `WAREPWSPSPQ` is IGHJ4 with one G deleted from its GGGG run, and `VGPGNPGHRLL` is IGHJ4 in the other shifted frame. None matches an in-frame human or mouse IGHJ allele.

**Supplementary Table S8.** J-frameshift prevalence and acceptance rate (%) per dataset, with the acceptance rate on sequences with an intact J in brackets. Prevalence is over the first 500,000 sequences of each run (all of ERR220445); platforms are from ENA run metadata. Every tool accepts most CAP351 frameshifts because they are shallow: in 1,774 of its 2,000 sampled sequences the first indel lies within 15 nt of the J end (Supplementary Table S7), against 206 of 2,000 for ERR220445 (`benchmarks/qualitative/j_frameshift_replication.py`).

| Dataset | Platform | J-frameshifted | Sampled | GRACER-HMMER | GRACER-NW | ANARCI | ANARCII | immunum | AntPack |
|---|---|---|---|---|---|---|---|---|---|
| ERR220445 (Bashford-Rogers *et al.* 2013) | 454 GS FLX Titanium | 29,293 (18.0%) | 2,000 | 8.6 (97.9) | 3.9 (97.5) | 8.6 (97.9) | 81.5 (98.1) | 86.0 (96.9) | 27.3 (54.7) |
| CAP351 (Setliff *et al.* 2018) | Illumina MiSeq | 16,825 (3.4%) | 2,000 | 87.4 (98.5) | 85.0 (98.5) | 87.3 (98.5) | 99.3 (98.5) | 99.1 (98.5) | 87.2 (88.8) |
| CAP256 (Johnson *et al.* 2018) | Illumina MiSeq | 990 (0.2%) | 990 | 6.5 (98.7) | 5.1 (98.9) | 6.4 (98.8) | 90.8 (98.9) | 94.9 (98.8) | 50.1 (90.0) |
| Z258 (Huang *et al.* 2016) | Illumina MiSeq | 755 (0.2%) | 755 | 4.8 (98.5) | 4.1 (98.6) | 4.8 (97.6) | 94.2 (98.7) | 95.8 (98.6) | 43.6 (89.0) |

### Prevalence in OAS

We listed every OAS unpaired data unit, took each run’s sequencing platform from ENA, and sampled 60 Illumina and 30 Roche 454 human heavy-chain runs (the largest unit of each), classifying the first 5,000 sequences of each run. Rates were weighted by unit size and combined using each platform’s share of the 1.89 billion unique sequences, with 95% CIs from bootstrapping over runs (`benchmarks/qualitative/oas_frameshift_prevalence.py`). Deep J-segment frameshifts are 35 times more common in Roche 454 runs, but Illumina runs make up 99.2% of OAS and contribute most deep J-segment frameshifts (Supplementary Table S9).

**Supplementary Figure S1.**
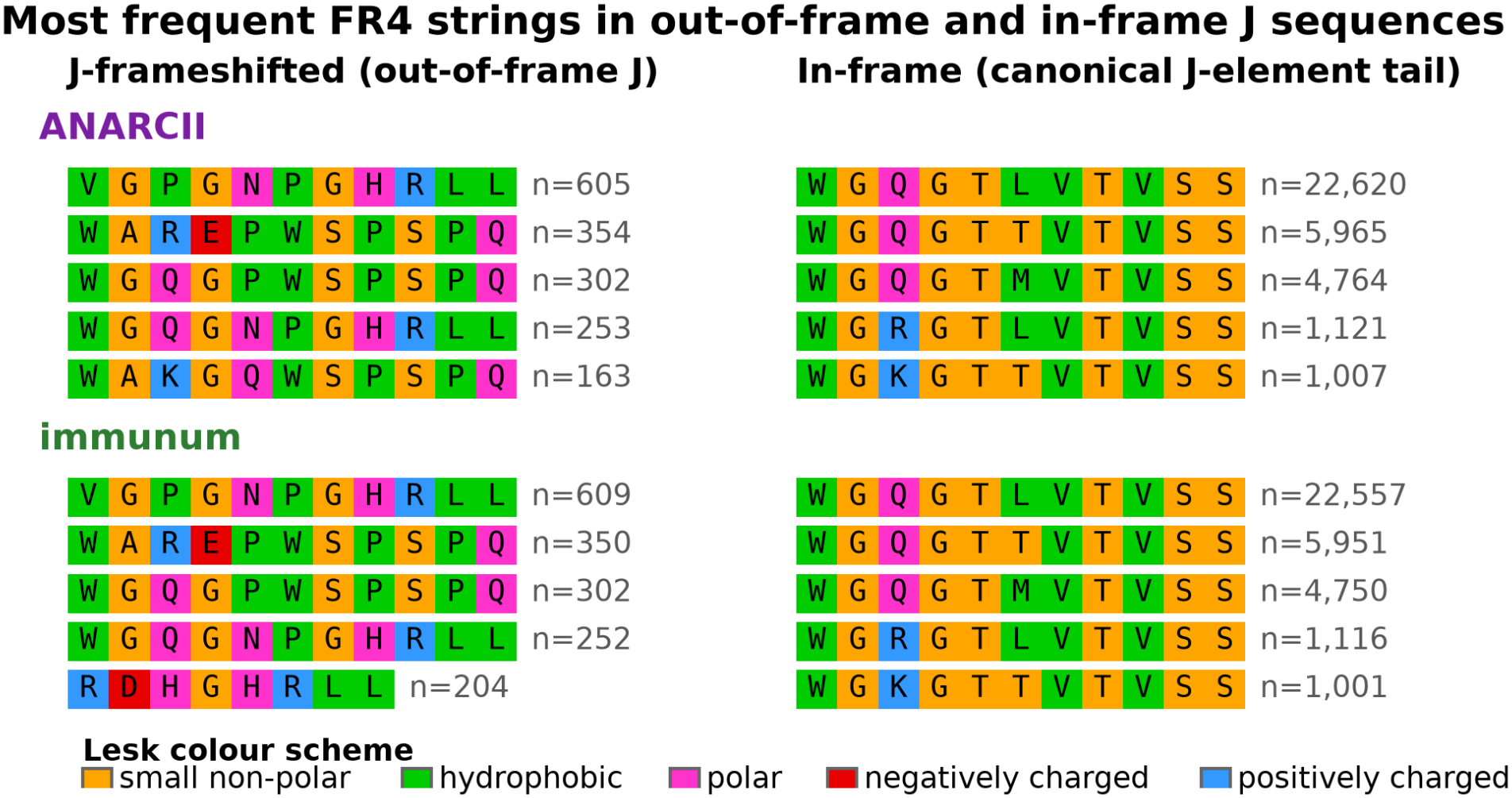
The five most frequent FR4 sequences reported by immunum and ANARCII on J-frameshifted and in-frame sequences among the first 50,000 sequences of ERR220445, coloured by the Lesk scheme. Frameshifted FR4s are out-of-frame translations of germline J; in-frame FR4s are the usual `WGQG…VSS` J ends.

**Supplementary Table S9.** Estimated J-frameshift prevalence in OAS human heavy chains (95% CI).

| Platform | Share of OAS sequences | Runs sampled | Any J-segment frameshift | Deep J-segment frameshift |
|---|---|---|---|---|
| Illumina | 99.2% | 60 | 0.39% (0.16–0.73%) | 0.16% (0.12–0.21%) |
| Roche 454 | 0.5% | 30 | 6.1% (3.4–10.3%) | 5.6% (3.0–9.5%) |
| OAS-wide | — | — | 0.42% | 0.19% (≈3.6 million sequences) |

### S12. Long CDR3s

Long CDR3s (here ≥26 aa) are common in broadly neutralising HIV antibodies (Yu and Guan 2014). They are hard for HMM-based tools because of the V–J insertion transition (Supplementary Section S3). Tools without an HMM insertion transition, such as ANARCII and immunum, do not have this problem.

### Effect of the modified transition

We ran GRACER-HMMER with hmmbuild’s and with the modified V–J transition on three HIV-donor bulk repertoires (CAP256, CAP351 and Z258 (Huang *et al*. 2016, Johnson *et al*. 2018, Setliff *et al*. 2018); 500,000 sequences each), with everything else unchanged. CDR3 length is IgBLAST’s, from the OAS export. A unique CDR3 counts as numbered with a full FR4 (≥8 aa) if any sequence carrying it is. With hmmbuild’s transition, the share with a full FR4 falls from 98.8% at ≤25 aa to 49.1% at 31–35 aa and 0.9% at 36–40 aa. With the modified transition it stays at 92–98% up to 40 aa (Supplementary Figure S2; Supplementary Table S11). Of the 1,771 unique CDR3s of 36–40 aa, 1,748 come from donor CAP256, most of them 37 aa. IgBLAST reports CDR3s of up to 81 aa, but each of the 23 unique CDR3s of ≥41 aa occurs in a single sequence, and most contain framework residues (such as the FR3 motif `DTAVYYC`) or end in a non-germline J motif, so they are unlikely to be genuine CDR3s. The change recovers 2,280 unique CDR3s and loses 14 (`benchmarks/qualitative/analyze_hiv_rescue.py`).

### Tool comparison

On the 24,557 unique sequences with a CDR3 of ≥26 aa, both GRACER backends give a full FR4 for 98.7–98.9% and match IgBLAST’s CDR3 for 99.1–99.4%, similar to ANARCII and immunum (Supplementary Table S10). ANARCI, which uses hmmbuild’s transitions unchanged, gives a full FR4 for 84.0%. Its human heavy-chain HMM has the same transitions as GRACER’s before the change; it does better than GRACER-HMMER with hmmbuild’s transition (69.3%) because, when an alignment stops before the J region with more than 30 residues left, ANARCI searches the sequence after Cys 104 again at a 10-bit threshold and joins the J match it finds to the V alignment.

**Supplementary Table S10.**
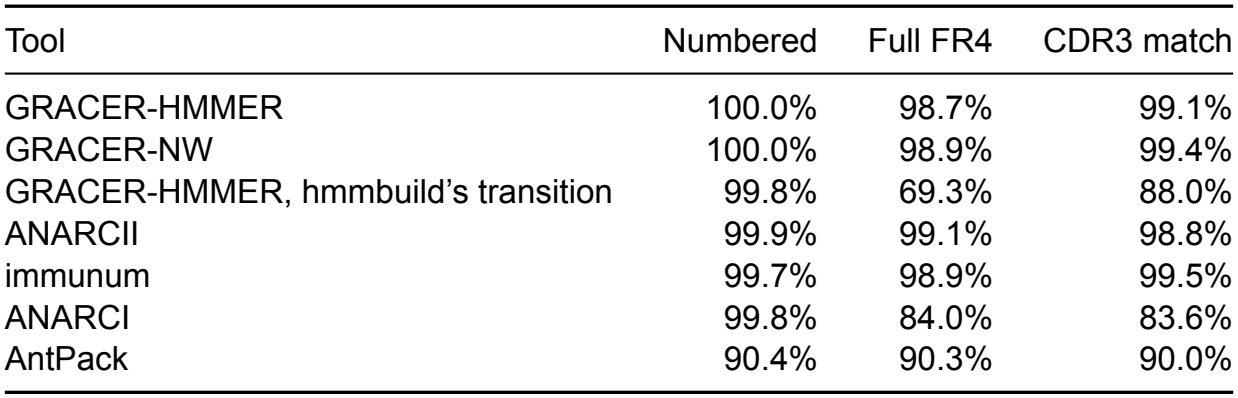
Numbering of 24,557 unique sequences with an IgBLAST CDR3 of ≥26 aa from three HIV-donor bulk repertoires. Full FR4, FR4 of ≥8 aa; CDR3 match, CDR3 identical to IgBLAST’s. With hmmbuild’s transition, CDR3 matches more often than FR4 is complete, because CDR3 is numbered up to the J motif even when the alignment stops before FR4. AntPack’s lower figures come from sequences it rejects.

| Tool | Numbered | Full FR4 | CDR3 match |
|---|---|---|---|
| GRACER-HMMER | 100.0% | 98.7% | 99.1% |
| GRACER-NW | 100.0% | 98.9% | 99.4% |
| GRACER-HMMER, hmmbuild’s transition | 99.8% | 69.3% | 88.0% |
| ANARCII | 99.9% | 99.1% | 98.8% |
| immunum | 99.7% | 98.9% | 99.5% |
| ANARCI | 99.8% | 84.0% | 83.6% |
| AntPack | 90.4% | 90.3% | 90.0% |

**Supplementary Figure S2.**
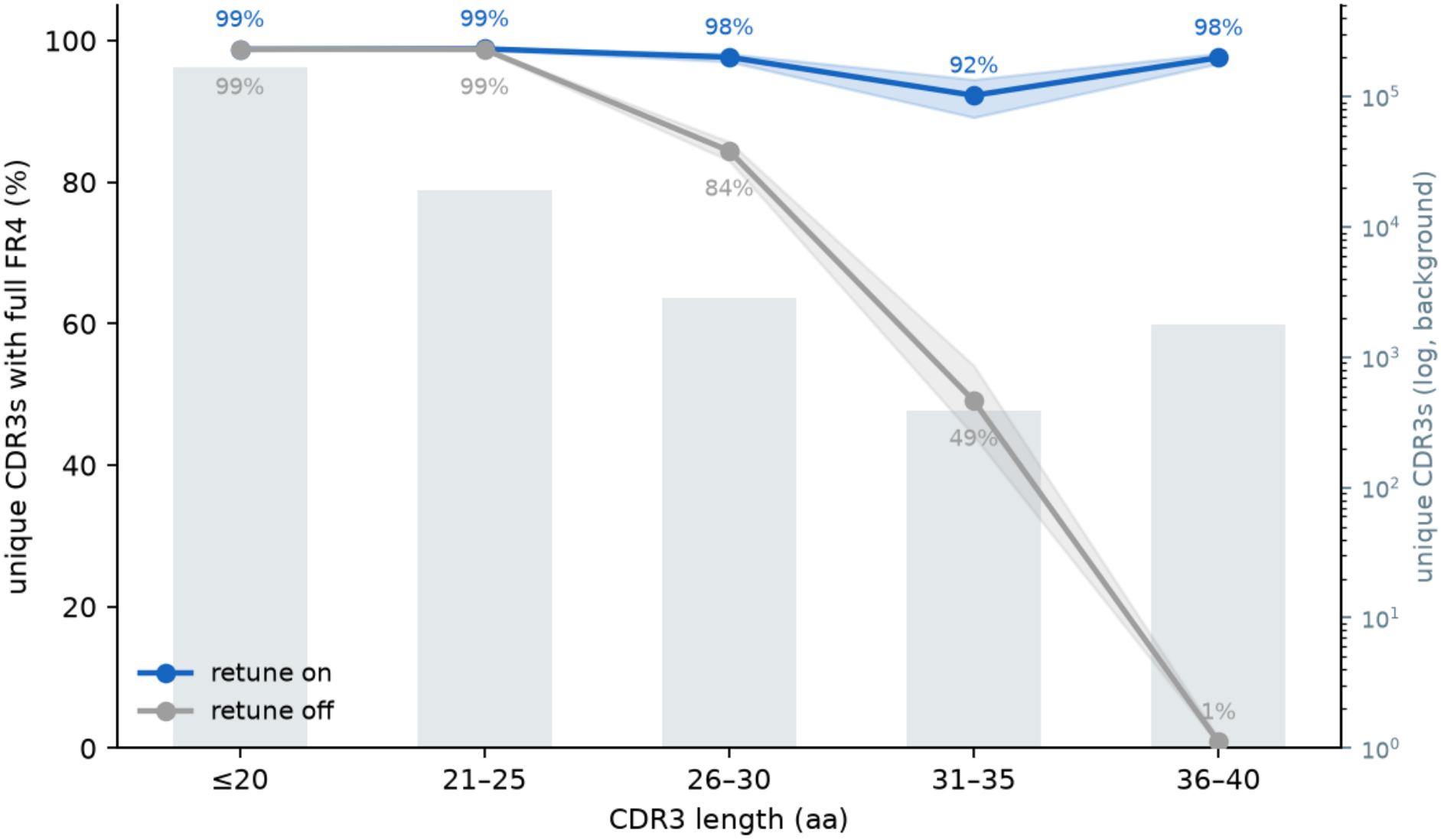
Share of unique CDR3s numbered with a full FR4 (≥8 aa) by GRACER-HMMER with hmmbuild’s and with the modified V–J transition, by IgBLAST CDR3 length, pooled over three HIV-donor bulk repertoires (Supplementary Table S11). Ribbons, Wilson 95% CIs; grey bars (log scale, right axis), number of unique CDR3s.

**Supplementary Table S11.** Unique CDR3s numbered with a full FR4 by GRACER-HMMER with hmmbuild’s and with the modified V–J transition, by IgBLAST CDR3 length, pooled over three HIV-donor bulk repertoires.

| CDR3 length (aa) | Unique CDR3s | hmmbuild’s | Modified | Recovered | Lost |
|---|---|---|---|---|---|
| ≤20 | 165,934 | 98.8% | 98.8% | 7 | 12 |
| 21–25 | 19,250 | 98.8% | 98.8% | 15 | 1 |
| 26–30 | 2,850 | 84.4% | 97.6% | 378 | 1 |
| 31–35 | 387 | 49.1% | 92.2% | 167 | 0 |
| 36–40 | 1,771 | 0.9% | 97.6% | 1,712 | 0 |
| ≥41 | 23 | 13.0% | 17.4% | 1 | 0 |

## S13. VHH identification and numbering

### Score

The VHH score (`vhh_score` column) is computed from the four FR2 hallmark positions (IMGT 42, 49, 50 and 52). The VHH reference residues are F42, E49, R50 and G, L or F at 52, and the VH reference residues are V42, G49, L50 and W52 (Muyldermans *et al*. 1994). At each position, a residue scores its BLOSUM62 (Henikoff and Henikoff 1992) similarity to the VHH reference (the best of G, L and F at 52) minus its similarity to the VH reference, scaled to [−1, 1] by the range of this difference over the 20 amino acids. The four values are averaged and rescaled to [0, 1], so a canonical VHH tetrad scores 1 and a canonical VH tetrad 0.

### Labelled data

Positives are VHHs from PLAbDab-nano (Gordon *et al*. 2025). PLAbDab-nano kept only entries its own random-forest classifier scored as VHH (threshold 0.45), so VHHs that resemble VH, such as humanised nanobodies, may be under-represented. Of its 1,975 unique sequences, we removed 10 with non-standard residues and 4 in which not all four hallmark positions were numbered, leaving 1,961. Negatives are 6,942 conventional heavy chains: human VH from OAS 1287171, mouse VH from five OAS bulk studies, and Thera-SAbDab (Raybould *et al*. 2020) heavy chains. Tetrad residues are read from GRACER-HMMER’s IMGT numbering. The score reaches a ROC AUC of 0.988, and at a threshold of 0.5 it identifies 96.7% of VHHs and misclassifies 0.01% of conventional chains (Supplementary Table S12). Requiring the four canonical hallmark residues identifies 51.1% of VHHs at the same specificity, or 77.9% when common alternatives such as Tyr42 and Gln49 are allowed. A simpler score, the number of the four positions that carry a VHH reference residue, ranks sequences almost as well (AUC 0.986) but identifies fewer VHHs with no conventional chain misclassified (93.6% against 96.0%), because BLOSUM62 gives partial credit for residues close to the VHH ones, such as Y42 or Q49. Of the 1,961 VHHs, 35 (18 of them from llama) carry the VH tetrad V42, G49, L50 and W52. No method based on these four positions, the score included, can identify them; they are 35 of the 65 VHHs the score misses (`benchmarks/qualitative/vhh_classifier_eval.py`).

### Camelid libraries

Li *et al*. (2016) sequenced conventional and heavy-chain-only antibody libraries separately from Bactrian camels (PRJNA321369). The score calls 92–95% of sequences from the heavy-chain-only libraries VHH, as expected. It also calls 38–61% of sequences from the conventional libraries VHH, although these should contain few VHHs. To test whether these are VHHs or misclassified conventional chains, we called each sequence’s V gene against alpaca germlines (GENE-DB has no camel IGH; 10,000 sequences per library) and labelled the gene VH- or VHH-type by its own germline hallmarks. Of conventional-library sequences called VHH, 95.0% come from VHH-type genes, which suggests the conventional libraries contain many VHH-like sequences. Their extra-cysteine rate agrees: 87.5% of conventional-library sequences called VHH carry a cysteine beyond the canonical two, close to the 92.0% of heavy-chain-only sequences called VHH and well above the 32.6% of conventional-library sequences called VH. Both labels rest on sequence features related to those the score uses, so they support but do not establish heavy-chain-only origin, which would need constant-region or experimental evidence. Of sequences from VH-type genes in either library, the score calls 94.5% VH, and of sequences from VHH-type genes, 99.5% VHH (Supplementary Table S12). The 94.5% is specificity against these germline-type labels. Heavy-chain-only antibodies that use VH-type genes with hallmark mutations would make it an underestimate, while wrong V or type calls, made against alpaca germlines, could bias it either way (`benchmarks/qualitative/camelid_germline_type.py`).

**Supplementary Table S12.** VHH identification by the VHH score and by hallmark rules. Sensitivity, share of VHHs called VHH; specificity, share of conventional chains called VH. The wider rule accepts F or Y at 42, E or Q at 49, R or C at 50 and any residue except W at 52.

| Method | ROC AUC | Sensitivity | Specificity |
|---|---|---|---|
| vhh_score ≥ 0.5 | 0.988 | 96.7% | 99.99% |
| Hallmark count (0–4) | 0.986 | — | — |
| Canonical hallmark rule | 0.756 | 51.1% | 100.0% |
| Wider hallmark rule | 0.890 | 77.9% | 100.0% |
| Camelid libraries, vhh_score ≥ 0.5 | 0.741 | 93.5% | 52.2% |
| Camel sequences by germline V type, vhh_score ≥ 0.5 | — | 99.5% | 94.5% |

### Numbering

All tools that number a PLAbDab-nano VHH agree with its ANARCI-derived CDRH3 for ≥99.4% of sequences, but AntPack rejects 181 of 1,975 (9.2%) with the error “Unexpected AA at conserved position”, raised by the FR2 hallmark residues. On 50,000 sequences from the camel libraries, with GRACER built from IMGT/GENE-DB camelid germlines, GRACER numbers 99.9% with either backend and AntPack 69.5% (Supplementary Table S13). AntPack’s conserved-position check rejects both 5′-truncated sequences and VHH hallmark residues. On the sequences they number, all tools agree with GRACER-NW at ≥99.1% of positions.

**Supplementary Table S13.** Coverage on 50,000 OAS bulk camel heavy-chain sequences. VHH, VHH score ≥ 0.5 (n = 39,753; 79.5% of sequences).

| Tool | Coverage (all) | Coverage (VHH) | Numbering concordance with GRACER-NW |
|---|---|---|---|
| GRACER-NW | 99.9% | 100.0% | 100% |
| GRACER-HMMER | 99.9% | 100.0% | 99.9% |
| ANARCI | 100.0% | 100.0% | 99.5% |
| ANARCII | 100.0% | 100.0% | 99.7% |
| immunum | 98.2% | 97.9% | 99.4% |
| AntPack | 69.5% | 70.4% | 99.2% |

## S14. TCR chains

On 10,000 chains from the OTS paired human TCR data (Raybould *et al*. 2024) (5,000 TRA and 5,000 TRB), both GRACER backends number every chain. ANARCI misses 14.7% of TRA chains, and immunum 7.4% of TRA and 5.1% of TRB chains (Supplementary Table S14). On the chains they number, all tools agree with GRACER at ≥99.6% of residues; a residue numbered by only one of the two tools counts as a disagreement. ANARCI agrees with GRACER on every V gene, and AntPack on all but 0.3% of TRA chains.

**Supplementary Table S14.**
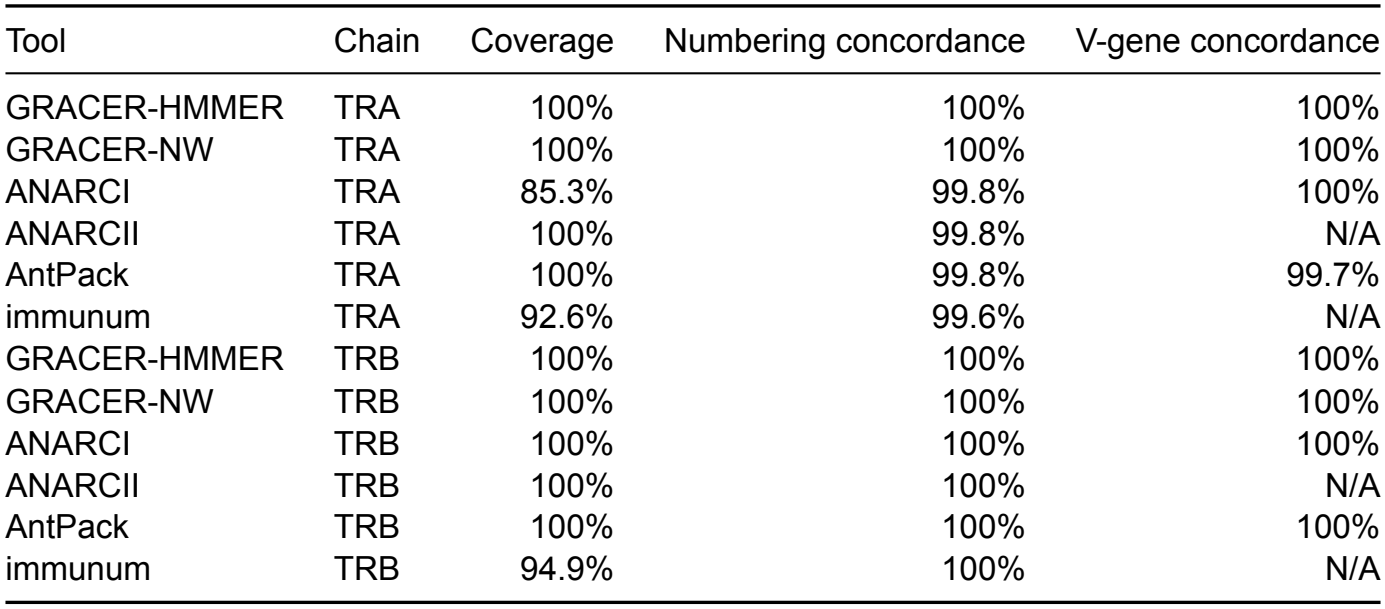
Coverage and concordance on TRA and TRB chains (n = 5,000 each). Numbering concordance is per residue, over the positions at which either tool numbers a residue.

### Germline calls against an independent reference

The OTS data carry V and J calls made by IgBLAST from the nucleotide sequences. Against them, both GRACER backends call the same V gene on 100% of TRB and 99.7% of TRA chains, and the same J gene on 100% of TRB and 98.8% of TRA chains; a call matches when any of its tied genes is the reference gene (`benchmarks/qualitative/tcr_vj_concordance.py`). All 62 TRA J disagreements are TRAJ58, an ORF in GENE-DB that the build’s `exclude_pseudogenes` filter drops along with pseudogenes; GRACER returns a tie of its closest functional J genes (TRAJ18, TRAJ22 and TRAJ53). The 14 V disagreements are TRAV38-2/DV8 chains called TRAV38-1. They start at the same IMGT position as the chains called correctly, so truncation does not explain them, and without the nucleotide sequences we could not find the cause.

### Speed

On 25,000 unique TRA and TRB chains, GRACER took 1.5–1.7 s with HMMER and 1.1–1.2 s with NW, 1.45× and 1.1× its time on 25,000 OAS heavy chains timed alternately in the same session (two rounds of three runs each; `python -m benchmarks.performance speed --dataset ots_paired --counts 25000`). The five paired OTS runs used here hold only 27,109 unique chains, so the test ran at 25,000 rather than the 100,000 sequences of Supplementary Section S9.

### TRAV/DV genes

ANARCI returns `no_hit` for 733 TRA chains, and GRACER assigns every one of them to a TRAV/DV gene or to TRAV38-1 (Supplementary Table S15). Five human TRAV/DV genes are used in both α and δ chains, and TRAV38-1 is a close paralogue of TRAV38-2/DV8. ANARCI’s TRAV HMM does not appear to cover all of these genes. GRACER builds these genes into both its α and δ references and lets the J gene decide the locus, since TRAJ and TRDJ genes do not overlap. With all four TCR loci allowed, it still calls all 5,000 TRA chains α.

**Supplementary Table S15.** TRA chains ANARCI returns as no_hit, by GRACER’s V-gene call, out of all TRA chains with that call.

| V gene (GRACER) | Dropped | TRA chains | Share dropped |
|---|---|---|---|
| TRAV14/DV4 | 198 | 198 | 100% |
| TRAV38-2/DV8 | 162 | 162 | 100% |
| TRAV38-1 | 121 | 121 | 100% |
| TRAV29/DV5 | 199 | 256 | 77.7% |
| TRAV36/DV7 | 32 | 64 | 50.0% |
| TRAV23/DV6 | 21 | 93 | 22.6% |
| **Total** | **733** | **894** | **82.0%** |

### TRG FR4

In IMGT numbering, FR4 starts at J-PHE or J-TRP 118 and ends between 127 and 129, depending on the J gene (Lefranc *et al*. 2003). Human TRGJ1, TRGJ2 and TRGJP end FR4 at 127, and the next residue, D, begins the TRGC1 and TRGC2 C-region (UniProt P0CF51, P03986). GRACER places 118 on the J motif when it builds its germline alignments, so FR4 length follows the J gene. On the γ chains of three PDB entries and a germline TRGV9–TRGJP1 chain, GRACER agrees with ANARCI, ANARCII and AntPack from position 115 to 127 (Supplementary Table S16). Those three tools number the first constant-region residue as 128, whereas GRACER leaves 128 empty. immunum agrees with GRACER at 118 to 128 on all four chains. TRGJP1 and TRGJP2 have a longer FR4 that ends at 129, one position past the end of the alignment models. No other TRGJ gene reaches 128, so on a γ chain GRACER numbers the J residue after 128 as 129; the other tools stop at 128 (`benchmarks/qualitative/trg_fr4_comparison.py`).

**Supplementary Table S16.**
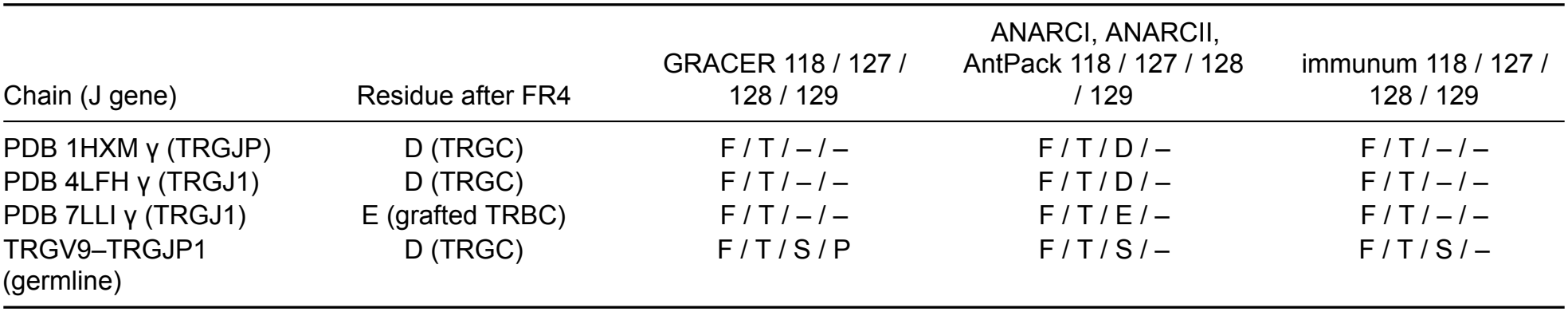
Residues at IMGT 118, 127, 128 and 129 on human γ chains (both GRACER backends agree). –, position empty.

## S15. Shark VNAR

### Germlines

VNARs, the variable domains of shark IgNAR, lack CDR2, and their FR4 lacks the WGxG motif. GRACER takes cartilaginous-fish germlines (108 IGHV, 114 IGHJ and 132 IGHD alleles from five sharks, two skates and a ratfish) from the IMGT/V-QUEST reference directory through the `aretasg/vquest-releases` archive, a weekly mirror that allows pinning by IMGT release or date. The VNAR germlines among them are those of nurse shark and wobbegong; the other six species carry conventional heavy-chain V genes with a CDR2. In IMGT numbering, positions 56–65 stay empty for the missing CDR2.

### Schemes

If a domain’s best hit is a nurse-shark or wobbegong germline and the scheme is not IMGT, GRACER leaves that domain unnumbered, counts it in `unnumbered_domains` and says so in a run notice; other domains in the same input are numbered as usual. On the command line, restricting a run to either species with a non-IMGT scheme is refused before any input is read. The other schemes would place residues in CDR2 positions and shift framework anchors, with no sign of the problem in the output. Conventional heavy chains of the other cartilaginous fish number under every scheme.

### Evaluation

On the 456 VNARs in PLAbDab-nano (Gordon *et al*. 2025), GRACER numbers every sequence, leaves CDR2 empty in all of them, and places the conserved Cys at IMGT 23 and 104 in 99.8% and 98.5% of sequences (Supplementary Table S17). The eight exceptions, seven without Cys104 and one without Cys23, come from two patents on semi-synthetic nurse-shark libraries and have no Cys at that position in the sequence. Where VNARs usually read TYRC before CDR3 (one-letter amino-acid code, ending in Cys104), these read TYRA, TYLA or TIVA; where they usually read SLTINC (ending in Cys23), the eighth reads SLTINF. Type 1 VNARs, which have an extra Cys at IMGT 40 (Greenberg *et al*. 1995, Streltsov *et al*. 2004), make up 28.3% of the set. ANARCI, AntPack and immunum do not number VNARs. ANARCII’s VNAR model was fine-tuned on numberings from this same set, so we do not compare against it. GRACER also reports V and J calls against a pinned IMGT release, which ANARCII’s VNAR model does not provide (`benchmarks/qualitative/analyze_vnar.py`).

**Supplementary Table S17.** GRACER-NW on the PLAbDab-nano VNARs (n = 456). Complete span, numbering covers IMGT 23 to 118.

| Metric | Count | Share |
|---|---|---|
| Numbered | 456 | 100.0% |
| Non-empty CDR3 | 451 | 98.9% |
| Complete V–CDR3–J span | 427 | 93.6% |
| CDR2 empty | 456 | 100.0% |
| Cys23 placed correctly | 455 | 99.8% |
| Cys104 placed correctly | 449 | 98.5% |
| Type 1 (Cys at 40) | 129 | 28.3% |
| Type 2 (no Cys at 40) | 327 | 71.7% |

## S16. FR1 fill for N-terminally truncated sequences

### Method

With `--fill-fwr1`, a domain whose first numbered residue is at IMGT 2–26 receives its missing FR1 residues from its V germline call, in a separate `fwr1_fill_aa` column. When several alleles tie for the V call, each position takes the most common residue among them, and positions where they disagree are listed in `fwr1_fill_ambiguous`. Filled residues never enter the numbering, region columns or identities. The default database leaves out V alleles that IMGT marks as 5′-partial. Without this, alleles that themselves lack the start of FR1, such as IGLV2-11*03 and IGKV2-40*02, won the V call over full alleles on truncated light chains, and 11% of light chains cut by 15 residues changed V gene.

### Evaluation

We took 991 heavy/light pairs from OAS 1287171 (Jaffe *et al*. 2022, Olsen, Boyles, and Deane 2022), a 5′ RACE single-cell library of sorted naive B cells with complete FR1, removed k residues from the start of each chain, and restored them with GRACER and with AbLang2 (Olsen, Moal, and Deane 2024) (`ablang2-paired`, restore mode, removed positions masked). We used AbLang2 because it is the current model and its package provides a restore mode; its paper did not evaluate restoration, but AbLang-1, which did, found germline filling and the language model about equally accurate on the first 15 residues (about 98% on heavy and 96% on light chains) (Olsen, Moal, and Deane 2022). Unfilled positions count as wrong (Supplementary Table S18). On light chains the two methods agree within 0.1 percentage points at every k. On heavy chains AbLang2 is ahead by 0.07–0.5 points. The gap is not somatic mutation: 95% of heavy chains carry no V mutation, and mutated residues account for at most 0.03 points of the gap. Nearly all of it is at unmutated residues: without its first residues, the sequence is called to an allele, or a tie among alleles, whose FR1 differs from the sequence’s own germline. AbLang2 was told how many residues were removed. AbLang2 was trained on the OAS paired sequences downloaded in November 2022, excluding a random test set of 100,000 pairs and chains missing more than 16 N-terminal residues (Olsen, Moal, and Deane 2024). Its training data therefore probably include the library used here. Positions flagged as ambiguous are 68– 92% correct on heavy chains for k ≥ 3 (`benchmarks/qualitative/fwr1_fill_accuracy.py --ablang --by-mutation`).

### Mutated chains

OAS 1287171 is almost unmutated, so we repeated the test on OAS 1287156 (Jaffe *et al*. 2022), a paired single-cell library in which 28% of heavy and 23% of light chains carry at least one V mutation. We used all 18,113 pairs numbered from IMGT 1 on both chains and removed k = 3, 9, 15 or 21 residues. Over all chains, GRACER restored 99.12–99.40% of heavy-chain and 99.31–99.55% of light-chain residues, within 0.11 points of AbLang2 (Supplementary Table S19). For both methods, accuracy falls with V mutation count, from 99.9–100% on unmutated chains to 87–93% on chains with 16 or more V mutations. The depth of the cut matters much less: on chains with up to five V mutations, accuracy changes by at most 0.7 points between k = 3 and k = 21. GRACER fills in germline residues, so it cannot restore those changed by somatic mutation; AbLang2 restored 0.7–5.3% of them. On chains with more than ten V mutations, 4– 13% of GRACER’s filled residues are wrong, against 4–10% for AbLang2. On the 372 heavy chains with 16 or more V mutations the gap is 0.8–1.5 points; the largest, 3.7 points, is on the 32 light chains with 16 or more at k = 21 (`benchmarks/qualitative/fwr1_fill_accuracy.py --by-mutation --paired benchmarks/data/1287156_1_Paired_All.csv.gz`).

**Supplementary Table S18.** Share of k removed N-terminal residues restored correctly (n = 991 pairs, OAS 1287171). Unfilled positions count as wrong.

| k | Heavy: AbLang2 | Heavy: GRACER | Light: AbLang2 | Light: GRACER |
|---|---|---|---|---|
| 1 | 100.00% | 99.50% | 100.00% | 100.00% |
| 3 | 99.97% | 99.70% | 100.00% | 100.00% |
| 6 | 99.33% | 99.19% | 99.83% | 99.83% |
| 9 | 99.50% | 99.37% | 99.89% | 99.81% |
| 12 | 99.54% | 99.45% | 99.80% | 99.80% |
| 15 | 99.60% | 99.52% | 99.83% | 99.83% |
| 18 | 99.66% | 99.52% | 99.85% | 99.84% |
| 21 | 99.71% | 99.59% | 99.86% | 99.84% |
| 24 | 99.72% | 99.62% | 99.86% | 99.86% |

**Supplementary Table S19.** Share of k removed N-terminal residues restored correctly on OAS 1287156, by V mutation count of the uncut chain (AbLang2 / GRACER, %). n is the number of chains. Unfilled positions count as wrong.

| Chain, V mutations | n | k = 3 | k = 9 | k = 15 | k = 21 |
|---|---|---|---|---|---|
| Heavy, all | 18,113 | 99.20 / 99.12 | 99.40 / 99.40 | 99.21 / 99.15 | 99.28 / 99.17 |
| Heavy, 0 | 13,012 | 100.00 / 100.00 | 99.97 / 100.00 | 99.93 / 99.90 | 99.94 / 99.90 |
| Heavy, 1–2 | 1,167 | 99.91 / 99.91 | 99.82 / 99.89 | 99.74 / 99.74 | 99.77 / 99.74 |
| Heavy, 3–5 | 1,023 | 98.89 / 98.89 | 99.06 / 99.15 | 98.74 / 98.74 | 98.86 / 98.77 |
| Heavy, 6–10 | 1,669 | 97.20 / 96.96 | 97.87 / 97.83 | 97.29 / 97.08 | 97.55 / 97.32 |
| Heavy, 11–15 | 870 | 94.44 / 93.95 | 96.30 / 96.08 | 95.20 / 94.94 | 95.60 / 94.82 |
| Heavy, 16+ | 372 | 89.70 / 88.17 | 93.10 / 92.32 | 91.83 / 91.02 | 92.29 / 91.12 |
| Light, all | 18,113 | 99.37 / 99.31 | 99.55 / 99.55 | 99.52 / 99.52 | 99.52 / 99.50 |
| Light, 0 | 14,002 | 99.88 / 99.88 | 99.92 / 99.95 | 99.87 / 99.90 | 99.91 / 99.93 |
| Light, 1–2 | 1,284 | 99.30 / 99.22 | 99.42 / 99.37 | 99.48 / 99.43 | 99.46 / 99.43 |
| Light, 3–5 | 1,593 | 98.43 / 97.95 | 98.57 / 98.51 | 98.66 / 98.61 | 98.56 / 98.52 |
| Light, 6–10 | 1,000 | 95.63 / 95.47 | 97.43 / 97.23 | 97.46 / 97.28 | 97.19 / 96.99 |
| Light, 11–15 | 202 | 92.08 / 91.75 | 94.28 / 94.00 | 94.13 / 93.89 | 93.54 / 92.88 |
| Light, 16+ | 32 | 90.62 / 90.62 | 90.62 / 90.62 | 91.67 / 90.62 | 90.77 / 87.05 |

## S17. Species outside the germline database

### Database

We tested how the `vertebrate` preset numbers species it does not contain. Built from GENE-DB release 2026-09-14, the preset has IGH, IGK and IGL of human, mouse and rabbit, IGH of alpaca, IGH and IGL of chicken and IGH of rainbow trout and zebrafish, plus cartilaginous-fish (Chondrichthyes) IGH from V-QUEST. These are the most completely annotated and widely used species of each group. Teleosts have two because trout alone misnumbered the start of FR1 on cyprinid heavy chains (zebrafish and grass carp). Close relatives were left out: in a build with great apes, lemur, horse and mink, human heavy chains were split across those species’ HMMs, so only 37% were labelled human, and the build ran 8× slower.

### Test domains

We also built a database of every GENE-DB species with IGH, IGK or IGL germlines, and took test domains from the 20 species in it that are not in the preset (Supplementary Table S20). For each species and chain we sampled up to 30 V alleles (seed 0) and joined each to the species’ first J allele in alphabetical order, with 4–10 random junction residues between them on heavy chains and 0–2 on light chains, as in a rearranged gene.

### Reference positions

V residues up to IMGT 105 and J residues from IMGT 118 keep their germline IMGT positions, which serve as the reference. The junction positions between them (IMGT 106–117) are not scored, since their numbering follows the scheme’s CDR3 rule rather than the germline; IMGT 105, in CDR3 but encoded by the V gene, is scored. For 14 of the 45 species and chain sets (415 domains: the heavy chains of both teleosts, both macaques, both orangutans, rat, cat, horse and platypus, and macaque kappa and lambda, dog lambda and ferret lambda chains), GENE-DB gaps the V genes outside the IMGT frame, and the database re-gaps them against a human seed HMM, keeping each allele’s first residue on IMGT 1 and its short FR1 gap on IMGT 10. For these sets the reference positions are GRACER’s own re-gapping rather than IMGT’s, so scores on them measure agreement with that reference, not an independent validation of it.

### Comparison

Each domain was numbered against the preset without any species restriction and, as a control, against the all-species database restricted to the domain’s own species. Each was also numbered with ANARCII’s antibody accuracy model on CPU (Greenshields-Watson *et al*. 2026), whose premise is that alignment fails on species its reference lacks. A domain counts as correct only if every scored residue gets its known position; a residue a tool leaves unnumbered counts as wrong.

### Results

All 1,138 domains were found and given the right chain type with the preset. 1,114 (97.9%) were numbered without error, against 1,133 (99.6%) with the species’ own germlines (Supplementary Table S20). Of 118,177 scored residues, 108 (0.09%) were misplaced with the preset and 16 (0.01%) with the control, and none was left unnumbered by either. Heavy chains were assigned mostly to alpaca or human HMMs, salmon to trout, grass carp to trout or zebrafish, and some rat and carnivore chains to mouse. Light chains were assigned mostly to human HMMs, and most rat kappa chains to mouse.

The 24 domains with errors had 1–19 scored residues (median 3) misplaced, all in the V region. Of the 108 misplaced residues, 83 are one or two positions from their IMGT position and 25 are further away, mostly CDR residues (19) placed across the CDR’s central gap or into the next framework. In 10, FR1 starts one position off: two grass carp IGHV9 heavy chains numbered against the trout HMM, and eight IGLV8 lambda chains of pig (five), cattle, goat and sheep. The other 14 have a gap placed a few residues from where IMGT puts it, in CDR1, FR2, CDR2 or FR3, mostly in sheep, lemur and goat light chains. Five of these, sheep and goat lambda chains with the error in CDR1, are also wrong against their own germlines.

### Comparison with ANARCII

ANARCII found every domain and gave it the right chain type, and numbered 1,082 (95.1%) without error. Outside fish, it failed on the same 22 light-chain domains as the preset. The difference is in the two teleosts, salmon and grass carp: the preset numbered 58 of their 60 heavy chains without error, ANARCII 26. On 30 of these chains (salmon 16, grass carp 14), ANARCII left the start of FR1 unnumbered, typically the first 14 residues, so numbering begins around IMGT 15. Of the 531 residues ANARCII got wrong, 406 were left unnumbered, all in FR1.

The fish reference positions come from GRACER’s own re-gapping, so we checked that the difference does not depend on them. An unnumbered residue is wrong under any reference: counting only those, the preset fails on none of the 60 fish heavy chains and ANARCII on 30. The re-gapping affects only residues a tool did number. There the preset placed 18 fish residues off the reference and ANARCII 37. Both of the preset’s two fish failures, and 4 of ANARCII’s 34, are failures only against the re-gapped positions. Elsewhere the re-gapping agrees with ANARCII: on the 355 non-fish domains with re-gapped references, every method matched every reference position. On the 723 domains with IMGT’s own gapping, the preset and ANARCII each numbered 701 without error.

**Supplementary Table S20.** Domains numbered without error, by species (GENE-DB 2026-09-14). Chains: H, heavy; K, kappa; L, lambda. Preset, the vertebrate preset without species restriction; own germlines, the all-species database restricted to the domain’s species.

| Species | Chains | Domains | Preset | Own germlines | ANARCII |
|---|---|---|---|---|---|
| *Bos taurus* | H, K, L | 57 | 56 | 57 | 56 |
| *Camelus dromedarius* | K | 8 | 8 | 8 | 8 |
| *Canis lupus familiaris* | H, K, L | 90 | 90 | 90 | 90 |
| *Capra hircus* | K, L | 29 | 26 | 27 | 26 |
| *Ctenopharyngodon idella* | H | 30 | 28 | 30 | 12 |
| *Equus caballus* | H, K | 45 | 45 | 45 | 45 |
| *Felis catus* | H, K, L | 72 | 72 | 72 | 72 |
| *Gorilla gorilla gorilla* | H, K, L | 90 | 90 | 90 | 90 |
| *Lemur catta* | H, K, L | 82 | 77 | 82 | 77 |
| *Macaca fascicularis* | H | 30 | 30 | 30 | 30 |
| *Macaca mulatta* | H, K, L | 90 | 90 | 90 | 90 |
| *Mustela putorius furo* | H, K, L | 90 | 89 | 90 | 89 |
| *Neogale vison* | H | 25 | 25 | 25 | 25 |
| *Ornithorhynchus anatinus* | H | 30 | 30 | 30 | 30 |
| *Ovis aries* | K, L | 35 | 30 | 32 | 30 |
| *Pongo abelii* | H, K, L | 90 | 89 | 90 | 89 |
| *Pongo pygmaeus* | H, K, L | 90 | 90 | 90 | 90 |
| *Rattus norvegicus* | H, K, L | 77 | 77 | 77 | 77 |
| *Salmo salar* | H | 30 | 30 | 30 | 14 |
| *Sus scrofa* | H, K, L | 48 | 42 | 48 | 42 |
| **Total** |  | **1,138** | **1,114** | **1,133** | **1,082** |

### Somatic mutation

The test domains above are unmutated germlines, while V genes in real repertoires carry somatic mutations. We repeated the test with 5%, 10% and 15% of V residues replaced by a random other residue, sparing the conserved Cys23, Trp41 and Cys104 (one random draw per rate; Supplementary Table S21). Every domain was still found and given the right chain type by every method. The preset’s share numbered without error fell by at most 0.6 percentage points, ANARCII’s by 3.3, from 95.1% to 91.8%.

**Supplementary Table S21.**
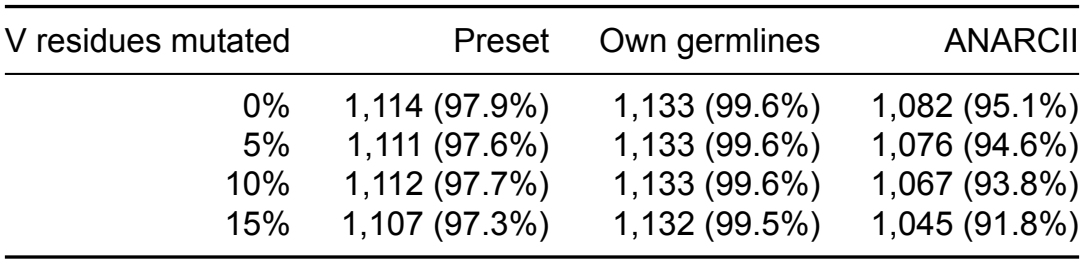
Domains numbered without error (of 1,138) with a share of V residues mutated at random.

| V residues mutated | Preset | Own germlines | ANARCII |
|---|---|---|---|
| 0% | 1,114 (97.9%) | 1,133 (99.6%) | 1,082 (95.1%) |
| 5% | 1,111 (97.6%) | 1,133 (99.6%) | 1,076 (94.6%) |
| 10% | 1,112 (97.7%) | 1,133 (99.6%) | 1,067 (93.8%) |
| 15% | 1,107 (97.3%) | 1,132 (99.5%) | 1,045 (91.8%) |

